# Hepatocyte Tet1 drives MASH fibrosis via Arf3-dependent Gpnmb production

**DOI:** 10.64898/2026.11.29.765844

**Authors:** Tianshu Gao, Mengxue Wen, Chuchu Chen, Fengyi Wang, Hua Ye, Yizhen Li, Mingqi Guo, Shiyi Fu, Chenghong Wang, Kai Li, Chen Qiu, Hongchao Cao, Junwei Su, KyeongJin Kim, Hongbin Sun, Chengfu Xu, Liang Dai, Utpal B. Pajvani, Junjie Yu

**Author notes:** These authors contributed equally to this work (Tianshu Gao, Mengxue Wen, Chuchu Chen, Fengyi Wang).

## Abstract

Progressive liver fibrosis dictates clinical outcomes in metabolic dysfunction-associated steatohepatitis (MASH). How injured hepatocytes epigenetically sustain profibrogenic paracrine signaling to activate hepatic stellate cells (HSCs) remains unclear. Here, we identified the DNA demethylase ten-eleven translocation 1 (Tet1) as an essential epigenetic driver of MASH fibrogenesis. Hepatic TET1 expression was markedly upregulated in MASH patients and mouse models, correlating with early fibrosis stage. Hepatocyte-specific *Tet1* deletion attenuated HSC activation and fibrogenesis in two MASH models, whereas *Tet1* overexpression aggravated fibrosis. Whole-genome bisulfite sequencing (WGBS) and methylation assays demonstrated that Tet1 catalyzes targeted DNA demethylation at the ADP-ribosylation factor 3 (*Arf3*) locus, derepressing *Arf3* to promote the production of glycoprotein nonmetastatic melanoma protein B (Gpnmb), which stimulates HSC activation. Upstream of this axis, enhanced retinoid catabolism in MASH hepatocytes induced homeobox A5 (Hoxa5), which directly bound the *Tet1* promoter to transactivate its expression. Therapeutically, systemic L-2-HG treatment suppressed Tet enzymatic activity and significantly attenuated established liver fibrosis without exacerbating steatosis or inflammation. In summary, our results uncover a pathogenic Hoxa5-Tet1-Arf3-Gpnmb axis wherein altered retinoid catabolism directs Tet1-dependent epigenetic remodeling in hepatocytes to sustain HSC activation. Targeting Tet1-driven DNA demethylation represents a promising antifibrotic approach in MASH.

## Introduction

Metabolic dysfunction-associated steatohepatitis (MASH) represents a growing global health crisis, with liver fibrosis severity serving as the primary histological predictor of liver-related morbidity and mortality ^1, 2, 3^. Fibrogenesis is orchestrated by the activation of quiescent hepatic stellate cells (HSCs) into extracellular matrix-secreting myofibroblasts. While lipotoxic hepatocyte injury and macrophage-driven inflammation ignite this response, emerging evidence reveals that chronically injured hepatocytes actively sustain this microenvironment by reconfiguring their secretome to deliver profibrogenic signals to neighboring HSCs ^4, 5, 6, 7, 8^. However, the epigenetic mechanisms that govern how stressed hepatocytes establish and sustain this pathological secretome remain poorly understood.

Dynamic alterations in DNA methylation govern transcriptional plasticity during tissue injury and repair ^9^. The Ten-eleven translocation (TET) family of dioxygenases converts 5-methylcytosine (5-mC) to 5-hydroxymethylcytosine (5-hmC) to facilitate active DNA demethylation ^10, 11^. Although recent studies have implicated Tet1 in biliary regenerative reprogramming and hepatic lipid handling during simple steatosis ^12, 13, 14^, whether active DNA demethylation governs parenchymal secretome remodeling and drives progressive fibrogenesis in MASH remains unknown. Concurrently, a hallmark feature of early HSC activation is the rapid depletion of intracellular retinoid stores, leading to disturbances in intrahepatic retinoid homeostasis and catabolism ^15, 16, 17, 18^. While a recent study demonstrates that hepatocyte populations, including distinct Lgr5-positive subsets, actively respond to perturbed retinoid flux to drive metabolic-dysfunction-associated steatotic liver disease (MASLD) progression^19^, how altered retinoid catabolism signals to the hepatocyte epigenetic machinery during fibrogenesis remains to be elucidated.

In this study, we demonstrate that hepatocyte Tet1 serves as an epigenetic conduit linking enhanced retinoid catabolism to the hepatocyte secretory response in MASH fibrosis progression. TET1 expression is elevated in human MASH liver biopsies and correlates with early fibrosis progression. Accelerated retinoid catabolism in MASH hepatocytes promotes homeobox A5 (Hoxa5)-dependent transcriptional activation of Tet1. Functionally, Tet1 catalyzes targeted DNA demethylation at the ADP-ribosylation factor 3 (Arf3) locus, driving Arf3-dependent glycoprotein nonmetastatic melanoma protein B (Gpnmb) production to stimulate HSC activation. Hepatocyte-specific Tet1 deletion substantially attenuates fibrogenesis in two distinct MASH mouse models, while pharmacological inhibition with L-2-hydroxyglutarate (L-2-HG) reduces established fibrosis. Collectively, our work uncovers a hepatocyte-HSC signaling axis governed by Tet1-mediated epigenetic remodeling, providing a rational framework for targeting DNA demethylation in MASH fibrosis.

## Results

### Hepatic Tet1 expression is increased in MASH

To investigate the role of genomic DNA methylation in MASH, we examined two diet-induced mouse models, including a western diet (WD) combined with sweetened drinking water and low-dose carbon tetrachloride (CCl_4_) ^20^, and a high-fat, choline-deficient and amino acid-defined diet (HFD-CDAA) ^21^. In wild-type (WT) mice subjected to both MASH models, we found 5-hmC levels were increased as compared to the relative control, whereas 5-mC levels remained unchanged (Fig. 1A and Fig. 1B). Because 5-hmC is catalyzed by the ten-eleven translocation (Tet) family of dioxygenases, we profiled all three members (Tet1-3) and observed that only Tet1 was consistently upregulated in both MASH models (Fig. 1C-F, Fig. S1A and Fig. S1B). To identify the cellular source of increased Tet1 expression in the MASH liver, we isolated hepatocytes (parenchymal cells, PCs) and non-parenchymal cells (NPCs) from WT mice fed chow or HFD-CDAA for 12 weeks, and found that Tet1 induction was restricted to hepatocytes (Fig. 1G and Fig. S1C-F). Immunofluorescence (IF) staining further confirmed specific nuclear accumulation of Tet1 in MASH hepatocytes (Fig. 1H).

**Figure 1.**
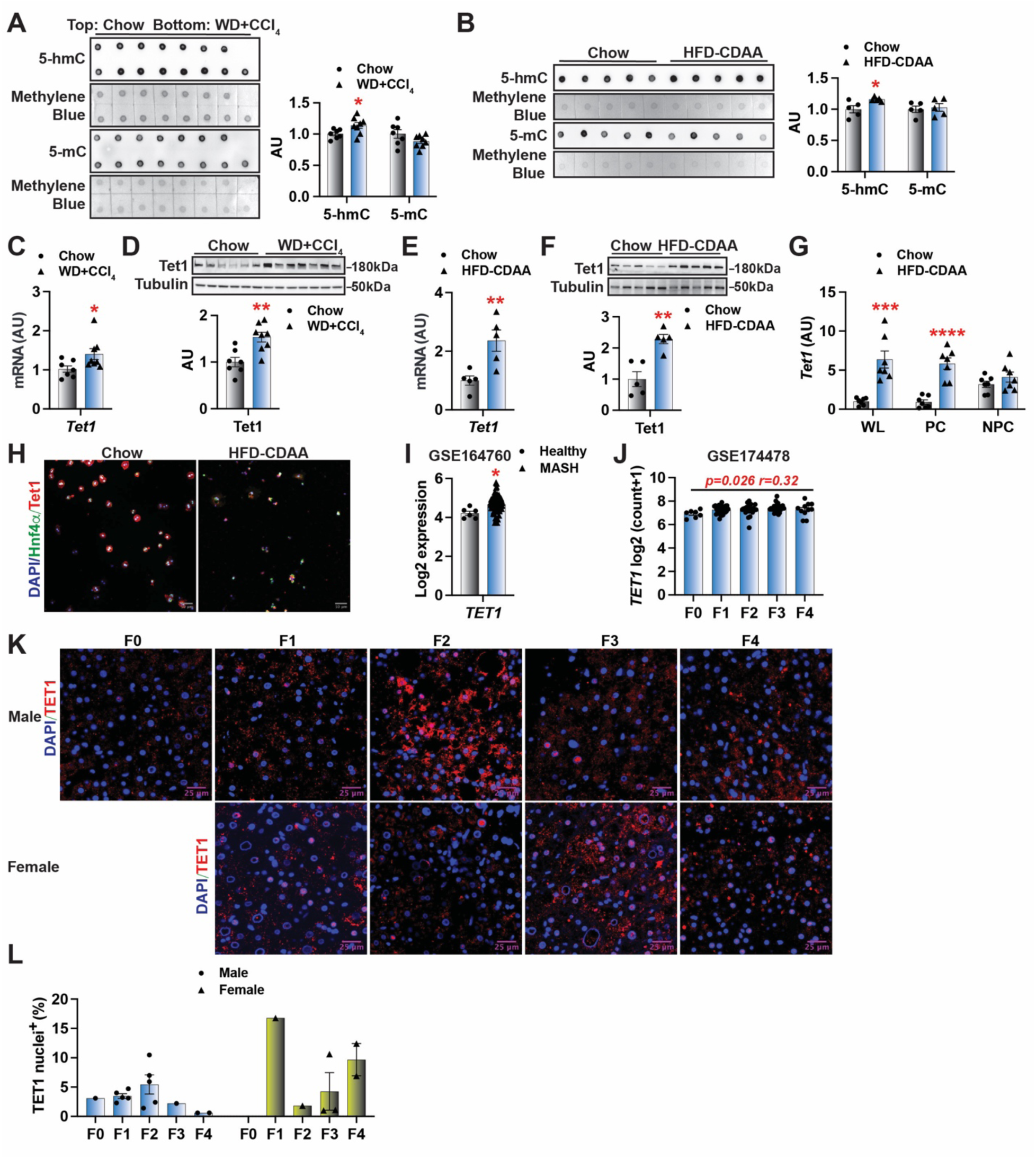
Hepatic Tet1 expression is increased in MASH. (A) 5-hmC and 5-mC levels in the liver of chow and WD+CCl_4_-induced MASH mice (n=7 and 8); (B) 5-hmC and 5-mC levels in the liver of chow and HFD-CDAA-induced MASH mice (n=5 per group); (C) Liver *Tet1* mRNA level in chow and WD+CCl_4_-induced MASH mice; (D) Liver Tet1 protein level in chow and WD+CCl_4_-induced MASH mice; (E) Liver *Tet1* mRNA level in chow and HFD-CDAA-induced MASH mice; (F) Liver Tet1 protein level in the livers of chow and HFD-CDAA-induced MASH mice; (G) *Tet1* mRNA level in whole liver (WL), hepatocyte (parenchymal cell, PC), and non-parenchymal cell (NPC) isolated from mice fed chow diet or HFD-CDAA for 12 weeks (n=7 per group); (H) Representative Immunofluorescence (IF) images of Tet1 in primary hepatocytes isolated from mice fed chow diet or HFD-CDAA for 12 weeks (n=5; scale bar, 50 µm), DAPI (blue), Hnf4α (green) and Tet1 (red); (I) Hepatic *TET1* expression in healthy and MASH subjects (GSE164760) (n=6 and 74); (J) Hepatic *TET1* expression in MASH patients stratified across fibrosis stages (GSE174478) (n=7, 29, 23, 24, and 11); (K) Representative IF staining of TET1 in liver specimens from MASH patients across fibrosis stages (n=21; scale bar, 25 µm), DAPI (blue), TET1 (red); (L) Quantification of hepatocyte TET1 fluorescence intensity from (K). All data are presented as mean ± sem. \**p* <0.05, \*\**p* <0.01, \*\*\**p* <0.001, and \*\*\*\**p* <0.0001 as compared to indicated control by two-tailed unpaired Student’s t-test (two groups) or two-tailed Spearman rank correlation (across fibrosis stages).

To determine clinical relevance, we analyzed TET1 expression in published human MASH transcriptomic cohorts ^22, 23, 24, 25^. *TET1* mRNA levels were elevated in MASH liver biopsies and positively correlated with fibrosis progression in the combined cohort, with a prominent positive trend observed in male patients (Fig. 1I, Fig. 1J and Fig. S1G). To validate these findings at the protein level, we performed IF staining for TET1 on liver specimens from 21 MASH patients across fibrosis stages. Consistent with the transcriptomic data, we detected hepatocyte TET1 induction during early-to-moderate fibrogenesis (F0-F2) in male patients; however, its expression subsided in advanced fibrosis (F3-F4) (Fig. 1K and Fig. 1L). These data suggest that hepatocyte-specific Tet1 upregulation in MASH coincides with altered DNA hydroxymethylation and early active fibrogenesis.

### Hepatocyte-specific Tet1 deletion attenuates MASH-induced liver fibrosis

To determine the role of hepatocyte Tet1 in MASH progression, we generated hepatocyte-specific Tet1 knockout mice by injecting *Tet1^flox/flox^* mice with adeno-associated virus (AAV) 8-TBG-Cre, designated *Tet1^HKO^*, followed by HFD-CDAA feeding for 12 weeks (Fig. 2A). Tet1 knockout efficiency was confirmed by reduced hepatic Tet1 mRNA and protein levels (Fig. 2B and Fig. 2C) relative to AAV8-TBG-Gfp-transduced littermate controls (*Tet1^WT^*). As hypothesized, reduction of hepatocyte Tet1 decreased liver 5-hmC levels (Fig. 2D).

**Figure 2.**
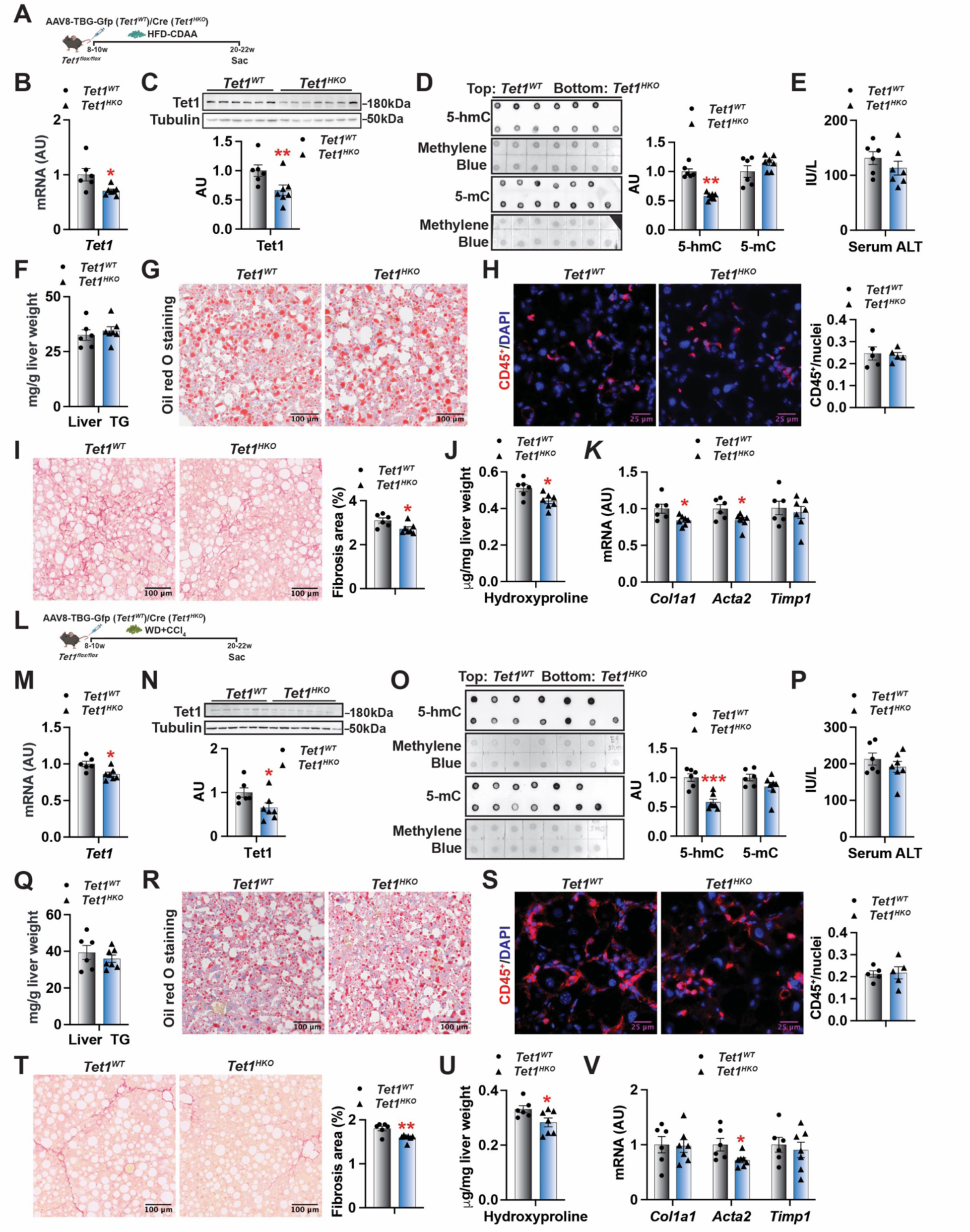
Hepatocyte-specific Tet1 deletion attenuates MASH-induced liver fibrosis. (A) Schematic for hepatocyte-specific Tet1 deletion in the HFD-CDAA MASH model. 8-10 weeks old *Tet1^flox/flox^* mice were injected with AAV8-TBG-Gfp (*Tet1^WT^*) or AAV8-TBG-cre (*Tet1^HKO^*) and fed HFD-CDAA for 12 weeks (n=6 and 7); (B) Liver *Tet1* mRNA level; (C) Liver Tet1 protein level; (D) Hepatic 5-hmC and 5-mC levels; (E) Serum ALT level; (F) Liver triglyceride (TG) level; (G) Representative image of liver Oil Red O staining (scale bar, 100 µm); (H) Representative image of liver CD45 IF staining (left), and quantitation of CD45 positive cell area ratio (right) (n=5; scale bar, 25 µm), DAPI (blue), CD45 (red); (I) Representative image of liver Sirius red staining (left) and quantitation of fibrotic area (right) (scale bar, 100 µm); (J) Liver hydroxyproline content; (K) mRNA levels of liver fibrogenic genes; (L) Schematic for hepatocyte-specific Tet1 deletion in the WD+CCl_4_ MASH model. 8-10 weeks old *Tet1^flox/flox^* mice were injected with AAV8-TBG-Gfp or AAV8-TBG-cre, and fed WD combined with sweetened drinking water and weekly injection of CCl_4_ for 12 weeks (n=6 and 7); (M-V) Corresponding molecular, histological, and biochemical analyses as in (B-K). All data are presented as mean ± sem. \**p* <0.05, \*\**p* <0.01, and \*\*\**p* <0.001 as compared to indicated control by two-tailed unpaired Student’s t-test.

Hepatocyte Tet1 deletion did not significantly affect liver weight (Fig. S2A), liver injury biomarkers (serum alanine aminotransferase [ALT] and aspartate aminotransferase [AST] levels; Fig. 2E and Fig. S2B), hepatic steatosis (serum and liver total triglyceride [TG] and cholesterol [TC] levels, alongside Oil Red O staining; Fig. 2F, Fig. 2G and Fig. S2C-E), or immune cell infiltration (CD45 immunoreactivity and inflammatory gene expression; Fig. 2H and Fig. S2F). Strikingly, however, hepatocyte Tet1 deficiency substantially reduced liver fibrotic area and hydroxyproline content (Fig. 2I and Fig. 2J). This was accompanied by significant downregulation of key fibrogenic markers, including collagen type I alpha 1 chain (*Col1a1*) and actin alpha 2 (*Acta2*) (Fig. 2K), suggesting that hepatocyte Tet1 promotes fibrogenesis during MASH progression without broadly altering steatosis or parenchymal injury.

To assess whether knocking out hepatocyte Tet1 can halt ongoing fibrosis progression, we fed *Tet1^flox/flox^* mice with HFD-CDAA for 6 weeks, then deleted hepatocyte Tet1 expression by AAV8-TBG-Cre administration, continuing HFD-CDAA feeding for an additional 6 weeks (Fig. S2G-J). Compared with AAV8-TBG-Gfp-transduced mice, delayed hepatocyte Tet1 deletion still inhibited MASH fibrosis progression by reducing liver fibrotic area, hydroxyproline content, and *Col1a1* and *Acta2* gene expression (Fig. S2K-M).

Given the sex-divergent correlation observed between TET1 expression and fibrosis progression in human cohorts (Fig. 1J-K), we next investigated whether the functional requirement for hepatocyte *Tet1* is conserved in females. Hepatocyte *Tet1* deletion in female *Tet1^flox/flox^* mice fed the HFD-CDAA regimen for 12 weeks similarly suppressed fibrogenic gene induction, as evidenced by reduced *Col1a1* expression (Fig. S2N-P). Furthermore, this protective effect was confirmed in a therapeutic cohort where hepatocyte *Tet1* was ablated after 6 weeks of HFD-CDAA feeding (Fig. S2Q-S). These data demonstrate that despite differences in clinical correlation profiles between sexes, hepatocyte *Tet1* functionally promotes fibrogenic gene expression in both male and female mice during MASH.

Finally, we evaluated the role of hepatocyte Tet1 in a second MASH model, WD+CCl_4_-MASH (Fig. 2L-O), where hepatocyte Tet1 knockout similarly reduced liver fibrotic area, hydroxyproline content and *Acta2* gene expression (Fig. 2T-V), without affecting liver weight, liver injury, hepatic steatosis and immune cell infiltration (Fig. 2P-S, and Fig. S2T-Y). Together, these data suggest that hepatocyte Tet1 plays a conserved profibrotic role across distinct MASH models.

### Increased hepatocyte Tet1 expression exacerbates liver fibrogenesis

We next tested whether increasing hepatocyte Tet1 expression is sufficient to induce fibrogenesis in liver. We used hydrodynamic tail-vein injection (HDTV) of plive-Tet1 plasmid in chow diet-fed WT mice (designated *Tet1^OE^*), which led to an approximate 2-fold increase in hepatic Tet1 as compared to plive-Con (*Con*) injected mice (Fig. S3A-C). This level of hepatocyte Tet1 overexpression produced only a tendency to higher liver 5-hmC levels (Fig. S3D), resulting in minimal changes in fibrogenic markers and collagen accumulation (Fig. S3E and Fig. S3F).

These findings suggested that elevated hepatocyte Tet1 expression alone is insufficient to initiate liver fibrogenesis in chow diet-fed mice, so we next tested whether it may exacerbate models of mild fibrosis, for example short-term (4 weeks) HFD-CDAA feeding^21^ (Fig. 3A). In this primed setting, forced hepatocyte Tet1 increased liver 5-hmC levels (Fig. 3B-D). In contrast to our observations in *Tet1^HKO^* mice, Tet1 overexpression during short-term HFD-CDAA feeding elevated serum ALT and hepatic TG levels, whereas Oil Red O lipid accumulation and CD45 immune cell infiltration remained unchanged (Fig. 3E-H). Notably, *Tet1^OE^* mice exhibited significant increases in liver fibrotic area, hydroxyproline content and fibrogenic gene expression relative to control mice (Fig. 3I-K).

**Figure 3.**
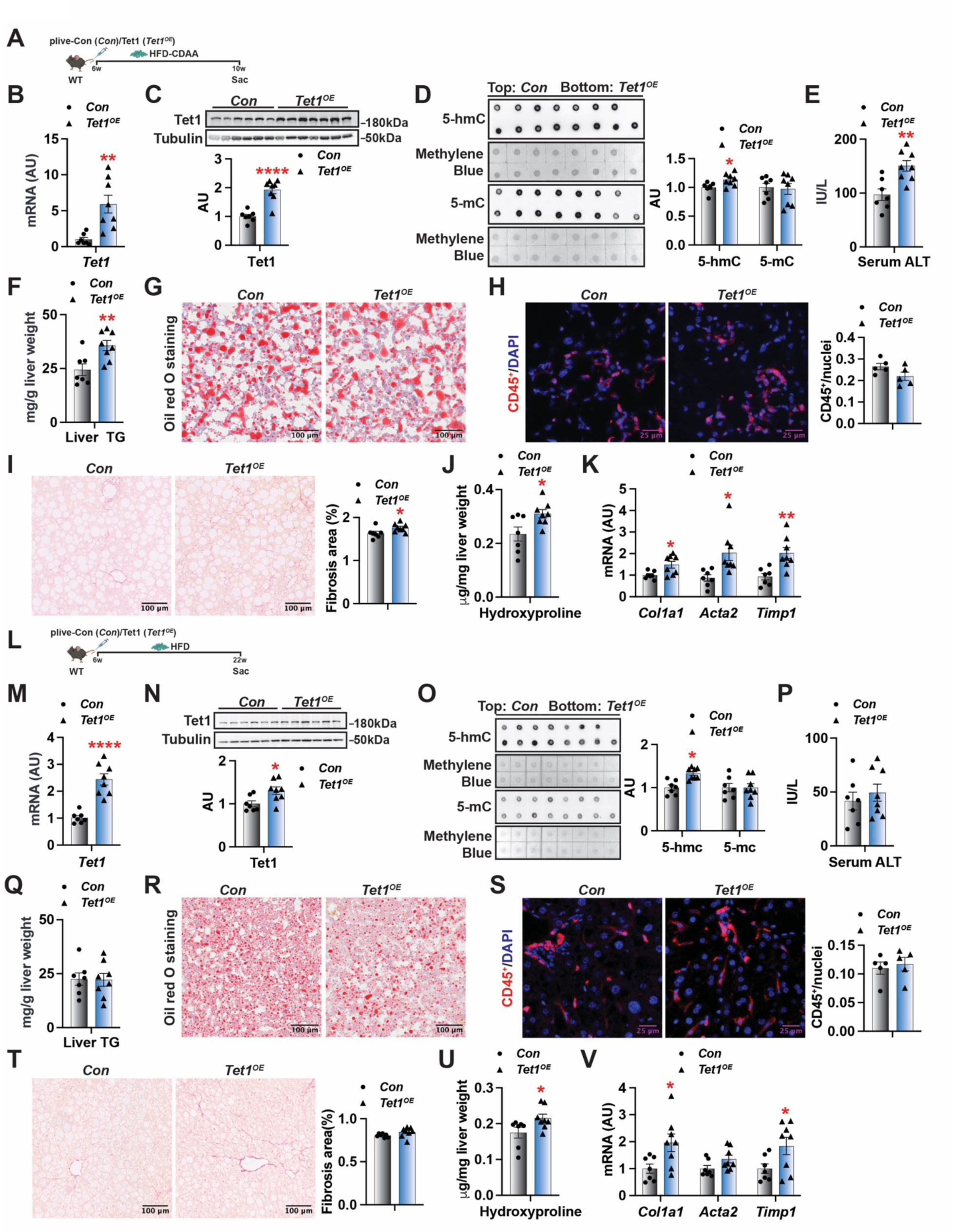
Increased hepatocyte Tet1 expression exacerbates liver fibrogenesis. (A) Schematic for hepatocyte Tet1 overexpression in HFD-CDAA MASH model. 6 weeks old wild-type (WT) mice were hydrodynamically injected with plive-Con (*Con*) or plive-Tet1 plasmid (*Tet1^OE^*) and fed HFD-CDAA for 4 weeks (n=7 and 8); (B) Liver *Tet1* mRNA level; (C) Liver Tet1 protein level; (D) Hepatic 5-hmC and 5-mC levels; (E) Serum ALT level; (F) Liver TG level; (G) Representative image of liver Oil Red O staining (scale bar, 100 µm); (H) Representative image of liver CD45 IF staining (left), and quantitation of CD45 positive cell area ratio (right) (n=5; scale bar, 25 µm), DAPI (blue), CD45 (red); (I) Representative image of liver Sirius red staining (left) and quantitation of fibrotic area (right) (scale bar, 100 µm); (J) Liver hydroxyproline content; (K) mRNA levels of liver fibrogenic genes; (L) Schematic for overexpression of hepatocyte Tet1 in HFD-fed mice. 6 weeks old WT mice were hydrodynamically injected with plive-Con or plive-Tet1 plasmid, and fed HFD for 16 weeks (n=7 and 8); (M-V) Corresponding molecular, histological, and biochemical analyses as in (B-K). All data are presented as mean ± sem. \**p* <0.05, \*\**p* <0.01, \*\*\**p* <0.001, and \*\*\*\**p* <0.0001 as compared to indicated control by two-tailed unpaired Student’s t-test.

We also tested this concept in a model of obesity which does not result in overt fibrosis, by feeding WT mice with high-fat diet (HFD) for 16 weeks, using the same Tet1 overexpression model (Fig. 3L-O). In this model, serum ALT, hepatic TG, Oil Red O staining and CD45 staining remained comparable to controls (Fig. 3P-S). Nevertheless, we again observed higher liver collagen content and fibrogenic gene expression (Fig. 3U and Fig. 3V). Likely due to the modest baseline fibrogenic drive of pure HFD feeding, fibrotic area exhibited an upward trend that did not reach statistical significance (Fig. 3T). Collectively, these data suggest that forced hepatocyte Tet1 promotes and exacerbates fibrogenesis in the presence of metabolic stress.

### Hepatocyte Tet1 promotes HSC activation through Arf3-dependent Gpnmb production

To elucidate potential mechanisms underlying Tet1-regulated fibrosis progression, we performed whole-genome bisulfite sequencing (WGBS) of liver genomic DNA from *Tet1^HKO^* and *Tet1^OE^* mice. Compared to controls, we identified 41 differentially methylated regions (DMRs) dynamically regulated by Tet1 in MASH liver (Fig. 4A). After excluding non-coding elements, genes with minimal hepatic abundance, and regions lacking reciprocal CG methylation changes between gain- and loss-of-function models, we identified Arf3 as a prominent candidate, where a 200-bp exonic region was hypomethylated in *Tet1^OE^* liver and hypermethylated in *Tet1^HKO^* liver (Fig. 4B and Fig. 4C). Arf3 encodes a small GTPase involved in vesicle biogenesis and protein trafficking ^26^; however, whether hepatocyte Arf3 contributes to paracrine HSC activation in MASH remains unknown.

**Figure 4.**
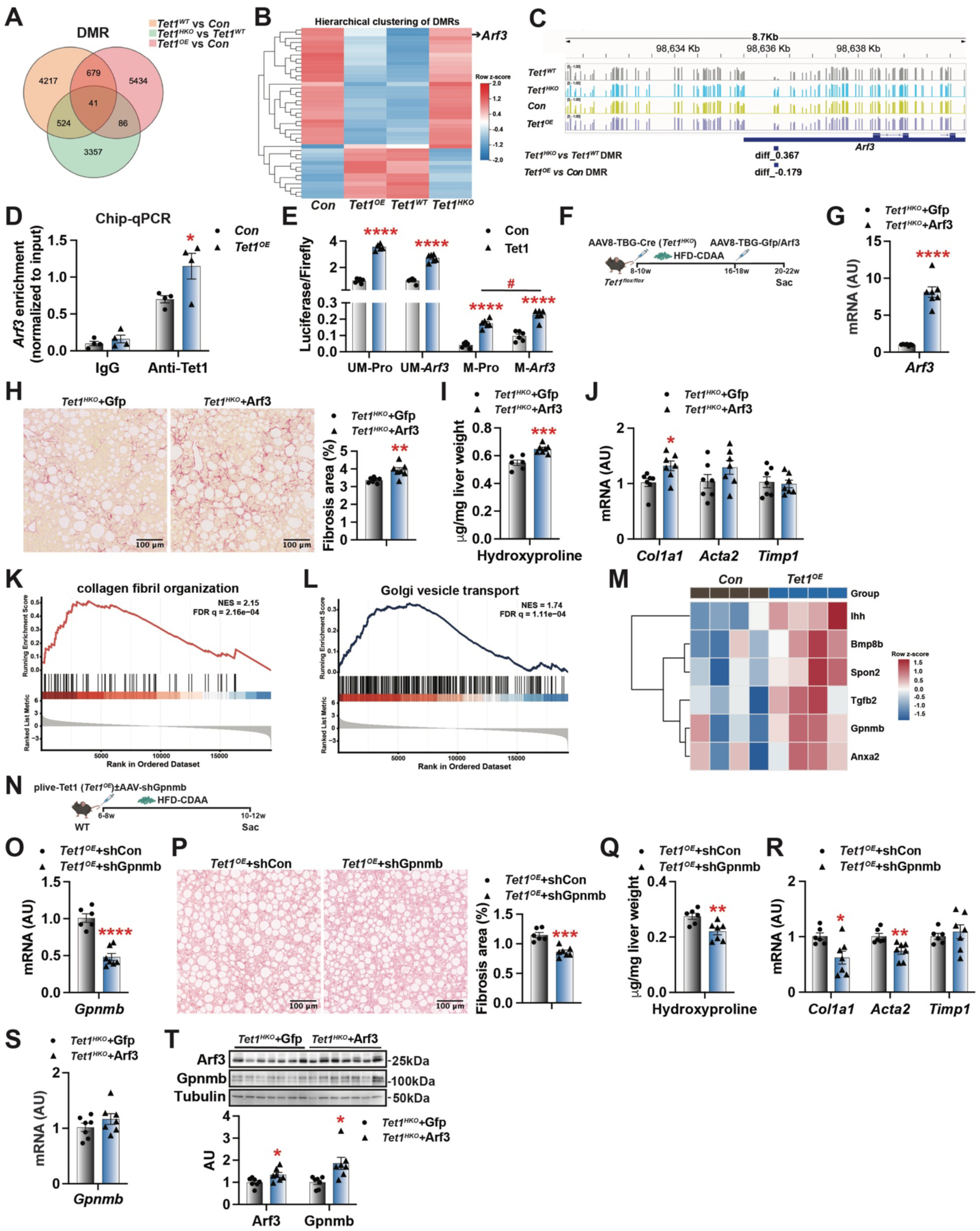
Hepatocyte Tet1 promotes HSC activation through Arf3-dependent Gpnmb production. (A) Venn diagram of differentially methylated regions (DMRs) identified by the whole genome bisulfite sequencing (WGBS) (n=3, 4, 3 and 4); (B) Hierarchical clustering heatmap of DMRs; (C) Integrative Genomics Viewer (IGV) tracks of CG methylation across the *Arf3* locus; (D) ChIP-qPCR analysis of Tet1 enrichment at the *Arf3* regulatory region in livers of mice fed chow diet or HFD-CDAA for 12 weeks (n=4 per group); (E) Relative luciferase reporter activity in AML-12 hepatocytes transfected with unmethylated (UM) or *in vitro* methylated (M) *Arf3* reporter constructs in the presence or absence of Tet1 expression plasmid (n=6 per group); (F) Schematic for overexpressing Arf3 in *Tet1^HKO^* mice. 8-10 weeks old *Tet1^flox/flox^* mice were injected with AAV8-TBG-cre and fed with HFD-CDAA for 8 weeks, followed by AAV8-TBG-Gfp or AAV8-TBG-Arf3 administration for an additional 4 weeks of diet feeding (n=7 per group); (G) Liver Arf3 mRNA level; (H) Representative image of liver Sirius red staining (left) and quantitation of fibrotic area (right) (scale bar, 100 µm); (I) Hepatic hydroxyproline content; (J) mRNA levels of liver fibrogenic genes; (K, L) GSEA plots of collagen fibril organization (K) and Golgi vesicle transport (L) gene sets from RNA-seq data of *Tet1^OE^* MASH liver (n=4 per group); (M) Heatmap of candidate hepatocyte secretome genes from RNA-seq analysis; (N) Schematic for Gpnmb knockdown in hepatocyte Tet1-overexpressing MASH mice. 6 weeks old WT mice were hydrodynamically injected with plive-Tet1, followed by AAV8-H1-shCon or shGpnmb injection and HFD-CDAA feeding for 4 weeks (n=6 and 7); (O) Liver *Gpnmb* mRNA level; (P) Representative image of liver Sirius red staining (left) and quantitation of fibrotic area (right) (scale bar, 100 µm); (Q) Liver hydroxyproline content; (R) mRNA levels of liver fibrogenic genes; (S, T) *Gpnmb* mRNA level (S) and Gpnmb/Arf3 protein levels (T) in the liver of Arf3 overexpressed *Tet1^HKO^* MASH mice (n=7 per group). All data are presented as mean ± sem. \**p* <0.05, \*\**p* <0.01, \*\*\**p* <0.001, and \*\*\*\**p* <0.0001 as compared to indicated control, ^#^*p* <0.05 as compared to indicate Tet1 overexpression condition in (E) by two-tailed unpaired Student’s t-test.

We first validated direct Tet1 binding at the exonic region within the Arf3 locus by chromatin immunoprecipitation (ChIP) (Fig. 4D). *In vitro* methylation of this regulatory element suppressed baseline luciferase activity, whereas co-transfection with a *Tet1*-expressing plasmid significantly elevated reporter transactivation (Fig. 4E). We next tested whether increasing Arf3 expression would abolish the protective effect of Tet1 deletion against fibrogenesis (Fig. 4F). Indeed, elevated hepatocyte Arf3 expression via AAV8-TBG-Arf3 reversed the antifibrotic phenotype of *Tet1^HKO^* mice, as evidenced by increased liver fibrotic area, hydroxyproline content, and fibrogenic gene expression (Fig. 4G-J).

To identify the downstream profibrotic mediators regulated by Arf3, we performed RNA sequencing (RNA-seq) on liver samples from HFD-CDAA-fed *Tet1^OE^* mice. Consistent with enhanced fibrogenesis and increased Arf3 expression, gene set enrichment analysis (GSEA) revealed significant enrichment of gene sets related to collagen fibril organization and Golgi vesicle transport (Fig. 4K and Fig. 4L). Cross-referencing differentially expressed genes (DEGs) lacking promoter or gene-body DMRs with known paracrine mediators of HSC identified six candidate genes upregulated by hepatocyte Tet1 (Fig. 4M), among which *Gpnmb* was consistently validated (Fig. S4A and Fig. S4B).

Gpnmb is a secreted glycoprotein implicated in MASH pathogenesis ^27, 28, 29^. To determine whether Gpnmb mediates Tet1-induced HSC activation, we knocked down *Gpnmb* expression using short-hairpin RNA (shRNA) in Tet1-overexpressing AML-12 hepatocytes (Fig. S4C) and collected conditioned medium (CM) to treat LX-2 HSCs. Gpnmb protein level was increased in CM from Tet1-overexpressing cells and effectively reduced by sh-Gpnmb (Fig. S4D). Reducing Gpnmb expression reversed Tet1-induced *COL1A1* expression in LX-2 cells (Fig. S4E). To validate this paracrine axis in vivo, we knocked down hepatic Gpnmb expression using AAV8-H1-shGpnmb in HFD-CDAA-fed mice with hepatocyte Tet1 overexpression (Fig. 4N and Fig. 4O). Hepatocyte Gpnmb knockdown significantly attenuated the exacerbated fibrotic area, collagen content, and fibrogenic gene expression conferred by Tet1 overexpression (Fig. 4P-R). Importantly, increasing hepatic Arf3 expression in *Tet1^HKO^* mice upregulated Gpnmb protein levels without altering its mRNA abundance (Fig. 4S and Fig. 4T), suggesting that Arf3 may post-transcriptionally promote Gpnmb protein production. Together, these findings suggest that hepatocyte Tet1 induces Arf3 to elevate Gpnmb protein abundance and secretion, thereby driving paracrine HSC activation and liver fibrosis.

### Tet1 expression in MASH liver is driven by retinoid catabolism-induced Hoxa5

Next, to investigate how Tet1 expression is increased in MASH hepatocytes, we analyzed putative transcription factor binding motifs within the first 3kb proximal promoter region of *Tet1*, and cross-referenced them with MASH-associated transcription factors. We identified an evolutionarily conserved Hoxa5 binding motif approximately 1 kb upstream of the *Tet1* transcriptional start site, which drove robust luciferase reporter activity in response to Hoxa5 (Fig. S5A and Fig. S5B). Confirming this, deletion of this specific binding site completely abrogated Hoxa5-induced Tet1 promoter activity (Fig. S5C), while ChIP-qPCR demonstrated significant enrichment of endogenous Hoxa5 at the *Tet1* promoter in livers of HFD-CDAA-fed mice compared with chow-fed controls (Fig. 5A). To evaluate the functional consequence of this interaction, we knocked down hepatocyte Hoxa5 expression using AAV8-H1-shHoxa5 in WT mice fed HFD-CDAA for 12 weeks (Fig. 5B). Hepatic Hoxa5 knockdown reduced *Tet1* expression, with a concomitant decrease in liver fibrotic area, collagen content, and fibrogenic gene expression (Fig. 5C-F). Conversely, overexpressing hepatocyte Hoxa5 in mice subjected to a short-term (4 weeks) HFD-CDAA challenge was sufficient to induce liver *Tet1* expression, expand fibrotic area, and upregulate fibrogenic gene expression, with a trend toward increased hydroxyproline content-effects that were abolished by concurrent hepatocyte-specific *Tet1* knockout (Fig. 5G-K). These data suggest that hepatocyte Hoxa5 induces Tet1 expression in MASH, leading to fibrosis.

**Figure 5.**
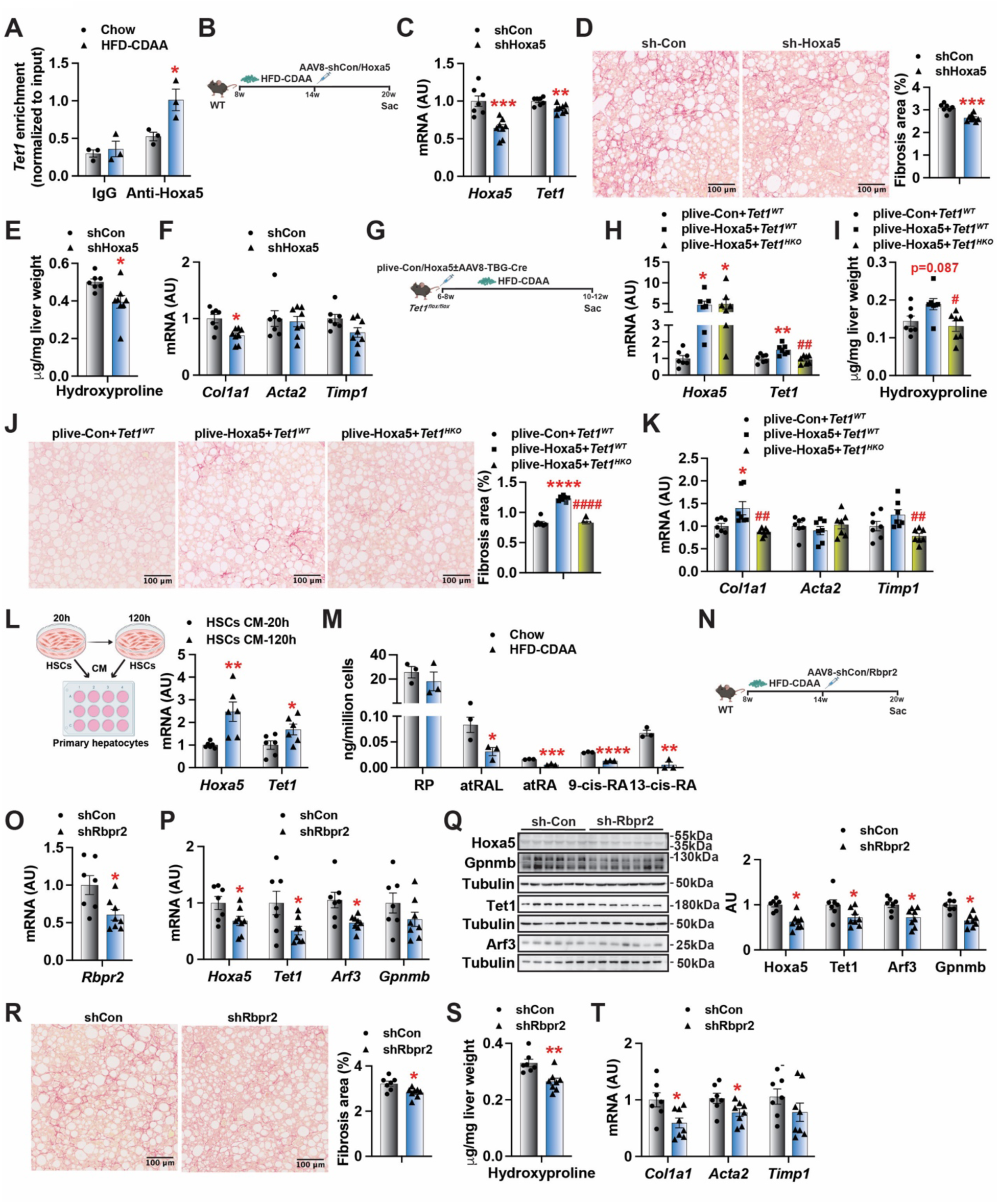
Tet1 expression in MASH liver is driven by retinoid catabolism-induced Hoxa5. (A) ChIP-qPCR analysis of Tet1 promoter enrichment following Hoxa5 chromatin immunoprecipitation in livers of mice fed chow diet or HFD-CDAA for 12 weeks (n=3 per group); (B) Schematic for knocking down Hoxa5 expression in HFD-CDAA MASH mice. 8 weeks old WT mice were fed with HFD-CDAA for 6 weeks, and injected with AAV8-H1-shCon or AAV8-H1-shHoxa5, continuing diet for additional 6 weeks (n=7 and 8); (C) Liver *Hoxa5* and *Tet1* mRNA levels; (D) Representative image of liver Sirius red staining (left) and quantitation of fibrotic area (right) (scale bar, 100 µm); (E) Liver hydroxyproline content; (F) mRNA levels of liver fibrogenic genes; (G) Schematic for Hoxa5 overexpression in hepatocyte Tet1-deficient MASH mice. 6-8 weeks old *Tet1^flox/flox^* mice were hydrodynamically injected with plive-Con or plive-Hoxa5, followed by AAV8-TBG-Gfp or AAV8-TBG-cre injection and HFD-CDAA feeding for 4 weeks (n=7 per group); (H) Liver *Hoxa5* and *Tet1* mRNA levels; (I) Liver hydroxyproline content; (J) Representative image of liver Sirius red staining (left) and quantitation of fibrotic area (right) (scale bar, 100 µm); (K) mRNA levels of liver fibrogenic genes; (L) Schematic (left) and qPCR analysis (right) of *Hoxa5* and *Tet1* expression in primary hepatocytes treated with CM collected from 20 h or 120 h cultured primary HSCs (n=6 per group); (M) UHPLC-MS/MS quantification of retinoid metabolites in hepatocytes isolated from mice fed chow diet or HFD-CDAA for 12 weeks (n=3); (N) Schematic for knocking down Rbpr2 expression in HFD-CDAA MASH mice. WT mice were fed with HFD-CDAA for 6 weeks and then injected with AAV8-H1-shCon or AAV8-H1-shRbpr2, followed by HFD-CDAA feeding for additional 6 weeks (n=7 and 8); (O) Liver *Rbpr2* mRNA levels; (P, Q) Hepatic mRNA levels of *Hoxa5*, *Tet1*, *Arf3*, and *Gpnmb* (P) and corresponding protein levels (Q); (R) Representative image of liver Sirius red staining (left) and quantitation of fibrotic area (right) (scale bar, 100 µm); (S) Liver hydroxyproline content; (T) mRNA levels of liver fibrogenic genes. All data are presented as mean ± sem. \**p* <0.05, \*\**p* <0.01, \*\*\**p* <0.001, and \*\*\*\**p <* 0.0001 as compared to indicated control, ^#^*p* <0.05, ^##^*p* <0.01 and ^###^*p* <0.001 as compared to Hoxa5 overexpression with AAV8-TBG-Gfp injection in (H-K) by two-tailed unpaired Student’s t-test (two groups) or one-way ANOVA followed by Tukey’s post-hoc test for multiple comparisons.

Hoxa5 is an established downstream target of retinoic acid receptor β (RARβ) ^30,31^. We therefore hypothesized that disrupted retinoid signaling during HSC activation promotes hepatocyte Tet1 expression. To test this, we isolated primary HSCs from WD+CCl_4_-MASH livers and collected CM either shortly after plating (20h, quiescent-like) or following prolonged culture (120h, fully activated). Consistent with our hypothesis, we observed that primary hepatocytes treated with CM collected from 120h cultured HSCs showed significant induction of *Hoxa5* and *Tet1* expression (Fig. 5L). Further profiling retinoid metabolites in hepatocytes isolated from mice fed chow or HFD-CDAA diet for 12 weeks, we noticed significant reduction in *all-trans* retinal (at-RAL), *all-trans* retinoic acid (at-RA), 9-cis-RA and 13-cis-RA, whereas retinyl palmitate levels remained unchanged (Fig. 5M). In line with these altered dynamics, expression of retinyl ester hydrolases, retinaldehyde dehydrogenases, RA-degrading cytochrome P450 enzyme (such as Cyp26a1), and canonical RA downstream targets were elevated (Fig. S5D and Fig. S5E), indicating accelerated retinoid turnover and catabolism in MASH hepatocytes.

To test whether blocking retinol uptake into hepatocytes attenuates Hoxa5 and subsequent Tet1 induction, we focused on the liver-enriched retinol transporter retinol binding protein receptor 2 (Rbpr2)^32, 33^, which was expressed at markedly higher levels than stimulated by retinoic acid 6 (Stra6) in hepatocytes (Fig. S5F). Rbpr2 expression was also increased in hepatocytes isolated from mice fed chow or HFD-CDAA diet for 12 weeks (Fig. S5G). We then administered AAV8-H1-shRbpr2 to knock down hepatic Rbpr2 in WT mice fed with HFD-CDAA for 12 weeks (Fig. 5N). Rbpr2 knockdown effectively suppressed the expression of key RA catabolic genes (Fig. 5O, Fig. S5H and Fig. S5I). In support of our hypothesis, liver Hoxa5, Tet1 and Arf3 were significantly reduced, along with Gpnmb protein abundance (Fig. 5P and Fig. 5Q), leading to a reduction in liver fibrotic area, collagen content and fibrogenic gene expression (Fig. 5R-T). Collectively, these findings suggest that accelerated hepatic retinoid uptake and catabolism induce Hoxa5 to drive Tet1 expression, thereby promoting fibrogenesis in MASH liver.

### L-2-HG inhibits Tet1 activity and reduces MASH diet-induced fibrosis

2-Hydroxyglutarate (2-HG) is a tricarboxylic acid (TCA) cycle-derived metabolite, that structurally resembles α-ketoglutarate (α-KG) and competitively inhibits α-KG-dependent dioxygenases, including the Tet family proteins ^34, 35, 36^. While D-2-HG is widely recognized as an oncometabolite produced by mutant isocitrate dehydrogenase (IDH), its enantiomer L-2-HG is a naturally occurring regulatory metabolite and a potent antagonist of Tet enzymatic activity^37^. To evaluate the therapeutic potential of pharmacological Tet inhibition in MASH without the oncogenic properties associated with D-2-HG, we administered (2*S*)-octyl-2-HG, a cell-permeable octyl ester derivative of L-2-HG, via tail-vein injection during the final 2 weeks of a 12-week HFD-CDAA regimen in WT mice (Fig. 6A). Effective inhibition of Tet1 activity with L-2-HG administration was verified by reduced whole liver genomic 5-hmC levels (Fig. 6B). Consistent with our genetic loss-of-function models, we observed that L-2-HG reduced liver fibrotic area, collagen content and fibrogenic gene expression without affecting liver weight, hepatic injury, hepatic steatosis, or CD45 immunoreactivity (Fig. 6C-I and Fig. S6A-E). Intriguingly, L-2-HG also repressed hepatic inflammatory gene expression (Fig. S6F), a change not observed in hepatocyte-specific *Tet1* knockout mice, suggesting that concurrent inhibition of other Tet family members or related dioxygenases may confer additional anti-inflammatory benefits.

**Figure 6.**
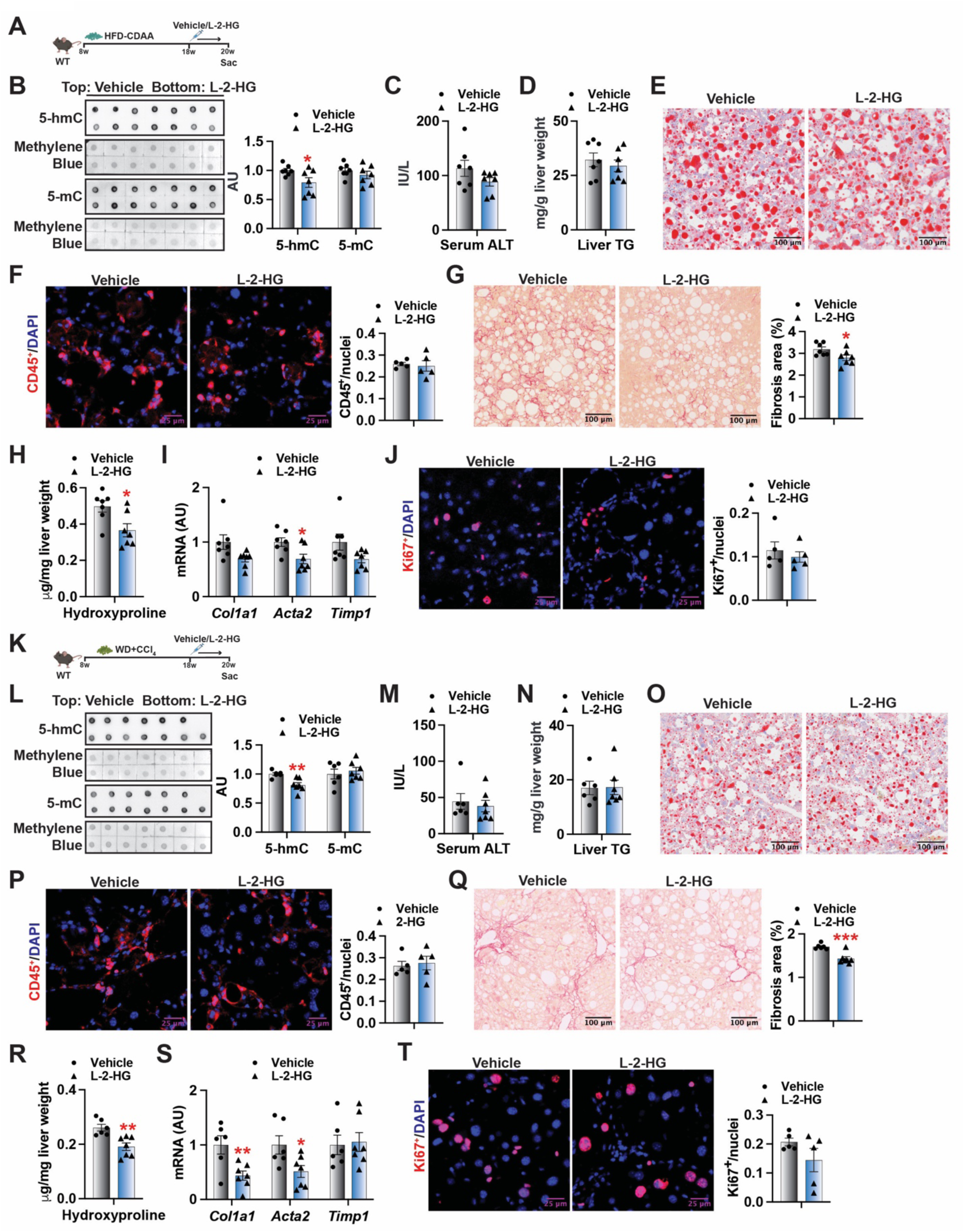
L-2-HG inhibits Tet1 activity and reduces MASH diet-induced fibrosis. (A) Schematic for L-2-HG treatment in HFD-CDAA MASH mice. 8 weeks old WT mice were fed with HFD-CDAA for 12 weeks, and administered L-2-HG (6 mg/kg body weight) or vehicle via tail-vein injection nine times over the final 2 weeks of feeding (n=7 per group); (B) Liver 5-hmC and 5-mC levels; (C) Serum ALT level; (D) Liver TG level; (E) Representative image of liver Oil Red O staining (scale bar, 100 µm); (F) Representative image of liver CD45 IF staining (left), and quantitation of CD45 positive cell area ratio (right) (n=5; scale bar, 25 µm), DAPI (blue), CD45 (red); (G) Representative image of liver Sirius red staining (left) and quantitation of fibrotic area (right) (scale bar, 100 µm); (H) Liver hydroxyproline content; (I) mRNA levels of liver fibrogenic genes; (J) Representative image of liver Ki67 IF staining (left), and quantitation of Ki67 positive cell ratio (right) (n=5; scale bar, 25 µm), DAPI (blue), Ki67 (red); (K) Schematic for L-2-HG treatment in WD+CCl_4_ MASH mice. 8 weeks old WT mice were fed with WD and sweetened drinking water with weekly injection of CCl_4_ for 12 weeks, and injected with 2-HG (6 mg/kg body weight) or vehicle through tail vein for nine times in the last 2 weeks (n=6 and 7); (L-T) Corresponding molecular, histological, and biochemical analyses as described in panels (B-J). All data are presented as mean ± sem. \**p* <0.05, \*\**p* <0.01, and \*\*\**p* <0.001 as compared to indicated control by two-tailed unpaired Student’s t-test.

We validated these therapeutic findings in our second MASH mouse model, and fed mice with WD for 12 weeks combined with sweetened drinking water and low-dose injection of CCl_4_ (Fig. 6K and Fig. 6L). As seen in the HFD-CDAA model, L-2-HG again reduced liver fibrotic area, collagen accumulation, fibrogenic gene expression, and inflammatory gene expression (Fig. 6Q-S and Fig. S6L), while exerting no discernable impact on hepatic lipid accumulation or parenchymal injury (Fig. 6M-P and Fig. S6G-K). Ki67 IF staining in both models confirmed that L-2-HG treatment did not alter hepatocyte proliferation (Fig. 6J and Fig. 6T). Overall, these results demonstrate that pharmacological inhibition of Tet1 effectively halts liver fibrosis, identifying a tractable therapeutic target within the hepatocyte-HSC cross-talk network.

## Discussion

Liver fibrosis represents the critical tipping point in MASH pathogenesis that dictates clinical outcomes, progression toward cirrhosis, and mortality ^1, 2, 3^. Although hepatic HSC activation drives extracellular matrix deposition, the epigenetic mechanisms that program stressed hepatocytes to sustain a profibrogenic secretome remain poorly defined. Here, we identify hepatocyte Tet1 as a central epigenetic driver of MASH fibrogenesis. Across clinical cohorts, hepatic *TET1* is induced during early-to-intermediate fibrosis stages, although this induction appears less pronounced in female patients and exhibits a relative decline in advanced cirrhosis in male patients, likely driven by extensive parenchymal loss and dedifferentiation. Despite clinical variations across sexes, hepatocyte-specific *Tet1* deletion in both male and female mice significantly protects against MASH-induced fibrosis, demonstrating that the functional machinery operates across both sexes. Mechanistically, WGBS and ChIP-qPCR identified *Arf3* as a direct functional target of Tet1-mediated DNA demethylation. While Arf1 participates in lipid droplet dynamics and oxidation^38, 39^, the role of Arf3 in chronic liver injury has remained unexplored. We demonstrate that Tet1-dependent demethylation derepresses *Arf3*, facilitating intracellular production of the profibrogenic factor Gpnmb. Although elevated hepatic and circulating Gpnmb marks fatty liver disease, its upstream control in stressed hepatocytes was unknown ^27, 28, 29^. Our rescue and knockdown experiments establish that Gpnmb acts downstream of Tet1 to activate hepatic stellate cells, linking epigenetic modulation to fibrogenic intercellular crosstalk.

Of note, previous studies have reported divergent metabolic phenotypes in Tet1-deficient mice under dietary challenge. Systemic *Tet1*-null mice were initially shown to exhibit increased body weight and upregulation of fatty acid synthesis genes after 12 weeks of high-fat diet (HFD) feeding^13^. In contrast, a subsequent study reported that both systemic and developmental hepatocyte-specific (driven by *Alb*-Cre) *Tet1* deletion protected against steatosis by repressing CD36-mediated free fatty acid uptake after prolonged (16 weeks) HFD feeding^14^. In our chronic MASH models (HFD-CDAA and WD+CCl_4_), hepatocyte-specific *Tet1* deletion using AAV8-TBG-Cre did not alter hepatic lipid accumulation or steatosis grade, though Tet1 overexpression in short-term HFD-CDAA feeding showed increased liver TG level. This discrepancy may reflect tissue and cell-specific functions of Tet1, as well as distinct roles during liver development versus adult liver homeostasis under varying metabolic stress conditions.

An unexpected finding of our study is that perturbed retinoid homeostasis serves as the upstream driver of *Tet1* transcription. Under physiological conditions, the liver stores up to 80% of total body retinoids, primarily as retinyl esters in quiescent hepatic stellate cells. While impaired intrahepatic retinol metabolism is a recognized hallmark of steatohepatitis^40, 41, 42^, its functional consequence within parenchymal cells has remained unclear. We demonstrate that MASH progression features enhanced hepatocyte retinoid catabolism and uptake via the retinol transporter Rbpr2. Hepatocyte-specific *Rbpr2* knockdown suppressed canonical retinoic acid target genes and attenuated diet-induced fibrosis, linking retinoid activation to the induction of Hoxa5, which directly binds and transactivates *Tet1* promoter. Intriguingly, chronic vitamin A administration, even within therapeutic ranges, has been reported to cause liver damage especially cirrhosis in clinical settings through unknown mechanisms ^43^. Our work offers a potential molecular explanation for this clinical phenomenon, suggesting that excessive hepatocyte retinoid flux and catabolism trigger aberrant Hoxa5-Tet1 signaling to exacerbate fibrosis.

There are several limitations in this study. First, while we show that Arf3 expression is required for Gpnmb protein production, the precise biochemical interactions connecting Arf3-dependent Golgi dynamics to Gpnmb processing and transport require detailed structural and trafficking analyses. Second, as our interventions were performed in rodent models, the translational potential in human MASH and fibrosis requires formal testing. These questions will be addressed in future studies.

In conclusion, our studies establish crosstalk between injured hepatocytes and activated HSCs during MASH progression. Both genetic and pharmacological inhibition of Tet1 ameliorated liver fibrosis in MASH mouse models, highlighting Tet1 as a promising therapeutic target for the treatment of MASH-associated liver fibrosis.

## Methods

### Human samples

Human liver biopsy specimens were obtained from patients with suspected MASH at the Affiliated Lihuili Hospital of Ningbo University (Ningbo, China). The study protocol and sample acquisition were approved by the Ethics Committee of the Affiliated Lihuili Hospital of Ningbo University (Approval No. 2026-245). For public transcriptomic analyses, human liver microarray and RNA-sequencing datasets were retrieved from the NCBI Gene Expression Omnibus (GEO) database under accession numbers GSE164760 and GSE174478^22, 23, 24^. All bioinformatics processing and statistical evaluations were conducted in R (v4.6.1).

### Mouse studies

All animal protocols were reviewed and approved by the Institutional Animal Care and Use Committee (IACUC) at Nanjing Medical University and China Pharmaceutical University, and all experimental procedures conformed to relevant ethical regulations for animal welfare. To assess sex-dependent functional effects, both male and female *Tet1^flox/flox^* mice were evaluated following hepatocyte-specific *Tet1* deletion in HFD-CDAA MASH model. Unless otherwise specified, all other experimental cohorts were conducted using male mice.

*Tet1^flox/-^* mice were obtained from Shanghai Model Organism Center (Cat. NO. NM-CKO-00075), bred and maintained in the animal facility of Nanjing Medical University. To generate hepatocyte-specific *Tet1* knockout mice, 8-10 weeks old *Tet1^flox/flox^* mice were injected with AAV8-TBG-Cre (Taitool, s0657-8) at a dose of 1.5×10^11 viral genome (vg) per mouse via the tail vein. AAV8-TBG-Gfp (Taitool, s0248-8) injection was used as a control. C57BL/6J wild type (WT) (6-8 weeks old) mice were purchased from GemPharmatech or Vital River laboratories, depending on availability.

For HFD-CDAA-induced MASH model, we fed mice HFD-CDAA (Research diet, A06071302) for 12 weeks. To assess whether hepatocyte Tet1 or Hoxa5 overexpression promotes fibrosis during MASH progression, a mild fibrosis model was generated by feeding mice HFD-CDAA for 4 weeks. For WD+CCl_4_-induced MASH model, we fed mice with WD (Teklad, TD.120528) for 12 weeks, with sweetened drinking water containing fructose (23.1g/L) and glucose (18.9 g/L). CCl_4_ was administered weekly by intraperitoneal injection at a dose of 0.2 µL/g body weight. For HFD-induced MASLD model, we fed mice HFD (Research diet, D12942) for 16 weeks.

### RNA sequencing (RNA-seq) and whole genome bisulfite sequencing (WGBS)

For RNA-seq, total RNA was purified, and submitted to Genewiz, China for quality control, library preparation and sequencing. Metadata, processed data file and raw data are available in the GEO database (GSE317960). For WGBS, liver samples were submitted to BGI Genomics. Metadata, processed data and raw data are available in the Genome Sequence Archive (GSA) (CRA038370).

### Cell isolation and cell culture

We isolated primary hepatocytes, non-parenchymal cells (NPC) and hepatic stellate cells (HSC) as previously described ^5, 44, 45^. Briefly, mice were anesthetized, and livers were perfused through the inferior vena cava with ethylene glycol tetraacetic acid (EGTA) buffer, followed by collagenase digestion. For NPC and HSC isolation, an additional pronase digestion step was included. Fully digested liver cells were collected. Primary hepatocytes were purified by Percoll centrifugation, while NPC and HSC were recovered by Nycodenz density centrifugation.

We cultured primary hepatocytes, HSC, AML-12 hepatocytes and LX-2 HSC in complete Dulbecco’s Modified Eagle Medium (DMEM) supplemented with 10% fetal bovine serum (FBS) and 1x penicillin-streptomycin. For transfection, lipofectamine 3000 (ThermoFisher, L3000015) was used according to the manufacturer’s instructions, and cells were harvested 48h after transfection. For conditioned medium (CM) collection, culture medium was replaced with DMEM containing 0.2% bovine serum albumin (BSA) for 12h prior to collection. Primary hepatocytes or LX-2 cells were treated with CM for 24h and harvested for qPCR analysis.

### Quantification of retinoid by ultra-high performance liquid chromatography-tandem mass spectrometry (UHPLC-MS/MS)

Primary hepatocytes were isolated from mice fed with chow diet or HFD-CDAA for 12 weeks, and sent to Shanghai ProfLeader Biotech Co. Ltd for targeted retinoid profiling (retinyl palmitate, *all-trans* retinal, *all-trans* retinoic acid, 9-cis-RA and 13-cis-RA). Cell pellets were resuspended in ice-cold saline, spiked with acitretin (internal control), and subjected to a two-step liquid-liquid extraction with *n*-hexane. Pooled extracts were dried under nitrogen, reconstituted in acetonitrile, and separated on an Acquity UPLC BEH C18 column (100 × 2.1 mm, 1.7 µm; Waters) using a water/acetonitrile/isopropanol gradient with 0.1% formic acid. Target analytes were quantified on a SCIEX Triple Quad 7500 system in ESI+ MRM mode and processed via SCIEX OS software (v4.0.2.188).

### Statistics

Data are presented as mean ± s.e.m. Sample sizes (n) are indicated in the figure legends. Comparisons between two groups were performed using two-tailed unpaired Student’s t-test. Multiple-group comparison were analyzed using one-way or two-way ANOVA followed by Tukey’s post-hoc test. Bivariate correlation analysis was performed using two-tailed Spearman rank correlation. P<0.05 was considered statistically significant.

**Additional information concerning the materials and methods can be found in the Supplementary materials.**

## Acknowledgements

We thank Haixia Wu for excellent technical support and members of the Yu laboratory for insightful discussions.

This work was supported by National Natural Science Foundation of China (Grant No. 82430110) to Hongbin Sun, the First Special Program for Recruiting Overseas Talents funded by the Ministry of Education of China (to Junjie Yu), China Pharmaceutical University start-up funding (to Junjie Yu), the Key Research and Development Program of Zhejiang Province (Grant No. 2024C03153) to Cheng fu Xu, National Research Foundation of Korea (NRF) grants funded by the Korea government (MSIT) (nos. RS-2025-00517394 and RS-2021-NR060097), the Korea Basic Science Institute (National Research Facilities and Equipment Center) grant funded by the MSIT (no. RS-2024-00400716) to KyeongJin Kim.

## Author Contributions

Utpal B.Pajvani and Junjie Yu conceived the project, designed the experiments, analyzed data, and wrote the manuscript. Tianshu Gao, Mengxue Wen, Chuchu Chen, Fengyi Wang, Fengyi Wang, Yizhen Li, Mingqi Guo, Chenghong Wang, and Shiyi Fu designed the experiments, performed the experiments, and analyzed data. Kai Li, Chen Qiu, Hongchao Cao and Junwei Su assisted with animal experiments, tissue collection, designed experiments and analyzed data. KyeongJin Kim, Hongbin Sun, Liang Dai, designed experiments and analyzed data, Chengfu Xu and Hua Ye designed experiments, collected liver samples from MASH patients, and analyzed data.

## Materials & correspondence

All unique materials generated from this study will be available upon request to Junjie Yu.

## Data availability

RNA-seq data is available in the GEO database under GSE317960 and WGBS data is available in the GSA database under CRA038370.

