## supplemental data for "Hepatocyte Tet1 drives MASH fibrosis via Arf3-dependent Gpnmb production"

### Supplemental Methods

#### Histological and immunofluorescence (IF) analysis

Mouse liver tissues were fixed in 4% paraformaldehyde (PFA) for 24h at 4°C and processed for paraffin embedding or frozen in OCT compound. Paraffin sections were stained with Picrosirius Red (Maokang Biotech, MM1036) to assess collagen deposition, scanned using a Hamamatsu NanoZoomer, and quantified for positive area using ImageJ. Frozen sections were stained with Oil Red O (MCE, HY-D1168), counterstained with hematoxylin, and scanned with an Olympus VS200. For IF, rehydrated paraffin or air-dried frozen sections were pre-permeabilized with 0.1% Triton X-100 in PBST, subjected to heat-induced antigen retrieval (95°C for 20 min), blocked, and incubated overnight at 4°C with primary antibodies against Tet1 (Abcam, ab191698, 1:100), HNF4α (Thermo Fisher, MA1-199, 1:200), Ki67 (Thermo Fisher, 14-5698-82, 1:100), or CD45 (BD Biosciences, 550539, 1:100). Following incubation with Alexa Fluor–conjugated secondary antibodies (donkey anti-rabbit 647, anti-mouse 488, or anti-rat 555; 1:500; Thermo Fisher), sections were mounted with DAPI counterstain and imaged on Zeiss Axioscan7. Ki67- and CD45-positive areas were quantified with ImageJ, and patient hepatocyte TET1 levels were quantified using QuPath.

#### Plasmid construction

We used CloneAmp HiFi PCR Premix (Takara, 639298) for PCR amplification, and In-Fusion® cloning system (Takara, 638948) or T4 DNA ligase (Thermo Fisher, EL0011) for inserting target sequences into plasmid backbone.

For *in vitro* experiments, the Tet1 coding sequences (CDS) were amplified from pcDNA3-Tet1 vector [1] (Addgene, #60938) and cloned into the N3-EGFP plasmid backbone. Tet1 promoter fragments containing Hoxa5 binding sites (mouse: -2570 AATTAAAG -2563, -2000 CATTACAG -1993, -831 CATTTCTG -824, -562 CACTAATT -555) were amplified from mouse genomic DNA, and inserted into the pGL4.22 plasmid backbone, generating pro-2.5K, pro-2.1K, pro-1K and pro-0.6K constructs. An *Arf3* genomic fragment spanning putative Tet1 demethylation sites (NC000081.7:98636201-98636400) was cloned into the pGL3-promoter vector (Miaoling Bio, P0194). *In vitro* CpG methylation of the construct was performed using M.SssI methyltransferase (Zymo Research, E2010), and complete methylation was verified by differential restriction digestion with methylation-sensitive HpaII (Thermo Fisher, FD0514) and methylation-insensitive MspI (Thermo Fisher, FD0544).

For *in vivo* experiments, Tet1 and Hoxa5 CDS were cloned into the plive plasmid backbone (Mirus Bio, MIR5420). Plive-Tet1 or plive-Hoxa5 vectors were diluted in TransIT®-EE Delivery Solution (Mirus, MIR5340), and delivered to mice by hydrodynamic tail vein injection at a dose of 30 μg per mouse. For viral delivery, the *Arf3* CDS was subcloned into pAAV-TBG-MCS-P2A-GFP (Miaoling Bio, P48639), and shRNAs targeting *Rbpr2* (5'-GAACTGATCAGCGTTACTAAA-3'), *Hoxa5* (5'-CCGGACTACCAGTTGCATAAT-3'), *Gpnmb* (5'-GTGTACATATTCTACTCATTA-3') were inserted into the AAV-H1 backbone. Recombinant AAV2/8 viral particles were packaged by Taitool Bioscience and administered via tail-vein injection at 3×10^11 vg/mouse.

#### DNA dot blot and western blot

DNA dot blot assays were performed as previously described [2-4]. Briefly, liver genomic DNA was extracted using DNeasy Blood and Tissue Kit (Qiagen, 69504) according to the manufacturer’s instructions. 500 ng denatured DNA was spotted on an Amersham™ Hybond-N+ nylon membrane (Cytiva, RPN303B), UV-crosslinked, blocked with 10% non-fat milk and incubated with 5-hmC (Active Motif, 39069, 1:5000) or 5-mC (Genetex, GTX629448, 1:2000) antibody at 4°C overnight. HRP-conjugated secondary antibody was applied the following day, and signals were detected using Tanon-5200Multi Chemiluminescent Imaging System. Dot intensities were quantified using ImageJ. 0.02% methylene blue (MB) staining was used as a loading control.

For western blot, liver tissues or cells were lysed in RIPA lysis buffer supplemented with protease and phosphatase inhibitor (Thermo Fisher, A32961). Protein concentration was determined. Samples were separated on SDS-PAGE and transferred to PVDF membranes. PVDF membranes were probed with anti-Tet1 (Abcam, ab191698, 1:2000), anti-Arf3 (Santa Cruz, sc-135841, 1:1000), anti-Hoxa5 (Affinity, DF4123, 1:1000), anti-Gpnmb (R&D, AF2330, 1:1000) and anti-Tubulin (CST, 2148s, 1:2500).

#### RNA extraction, qPCR and chromatin immunoprecipitation (ChIP)-qPCR

We used TRIzol™ reagent (Thermo Fisher, 15596018CN) to extract RNA. Total RNA was reverse-transcribed to cDNA using High-Capacity cDNA Reverse Transcription Kit (Thermo Fisher, 4368813). qPCR was performed using SYBR Green Master Mix (Thermo Fisher, a57156) on LightCycler® 96 Instrument (Roche) or QuantStudio™ 3 system (Thermo Fisher).

For ChIP-qPCR, 75 mg liver tissue per mouse was fixed, homogenized and chromatin was fragmented. Immunoprecipitation was performed using IgG and Hoxa5 antibodies (Affinity, DF4123) following the protocol of SimpleChIP® Plus Enzymatic Chromatin IP Kit (CST, 9004s). Enriched DNA fragments were quantified by qPCR using *Tet1* promoter-specific primers (Forward: 5'-GGATAGTACGGTGATGGTGGG-3'; Reverse: 5'-TCAGACCAGGCTTCTTTGGG-3'), or *Arf3* regulatory region primers (Forward: 5'- TAGGGGCTTAGAAACGGCA-3'; Reverse: 5'-TGTGTTCTCTACATGGGGGT-3').

#### Biochemical analysis

We measured liver and serum triglyceride (TG) and total cholesterol (TC) levels, serum aspartate aminotransferase (AST) and alanine aminotransferase (ALT) levels, and liver hydroxyproline level using commercial assay kits (Nanjing Jiancheng Bioengineering Institute: TG A110-1-1, TC A111-1-1, ALT C009-1-1, AST C010-1-1, and Hydroxyproline A030-2-1) according to the manufacturer’s protocols.

### Supplemental Figures

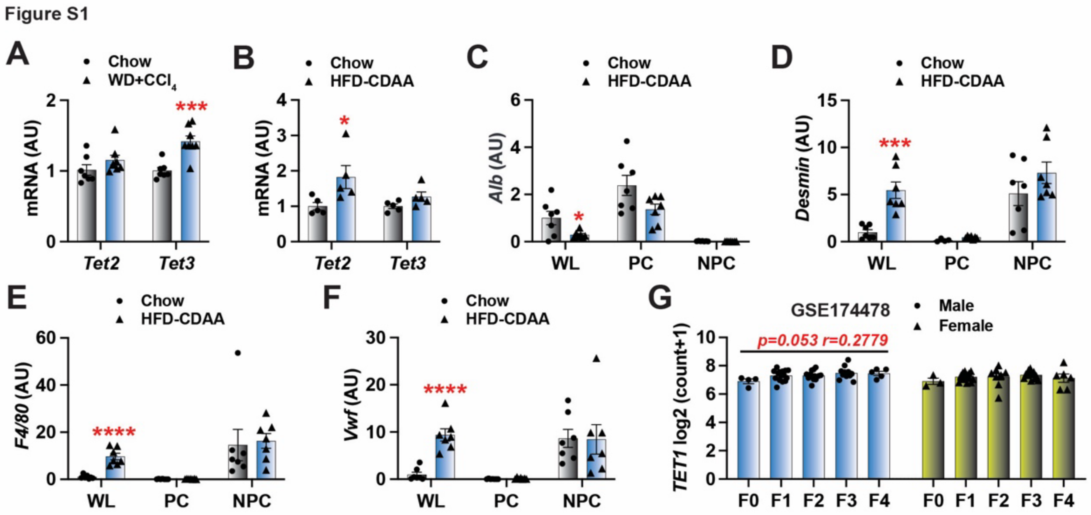


**Fig. S1. Tet2 and Tet3 expression, validation of cell isolation from MASH liver, and *TET1* expression across human MASH fibrosis stages. Related to Figure 1.** (A) *Tet2* and *Tet3* mRNA levels in the livers of chow and WD+$CCl_4$-induced MASH mice (n=7 and 8); (B) *Tet2* and *Tet3* mRNA levels in the livers of chow and HFD-CDAA-induced MASH mice (n=5 per group); (C-F) mRNA levels of hepatocyte marker *Albumin* (*Alb*) (C), hepatic stellate cell marker *Desmin* (D), Kupffer cell marker *F4/80* (E) and endothelial cell marker von Willebrand factor (*vWf*) (F) in WL, PC, and NPC isolated from mice fed chow diet or HFD-CDAA for 12 weeks (n=7 per group); (G) Hepatic *TET1* expression across fibrosis stages in male (n = 49) and female (n = 45) MASH patients from the GSE174478 dataset. All data are presented as mean ± sem. $*p < 0.05$, $**p < 0.01$, $***p < 0.001$, and $****p < 0.0001$ as compared to indicated control by two-tailed unpaired Student’s t test (two groups) or two-tailed Spearman rank correlation (across fibrosis stages).

Figure S2

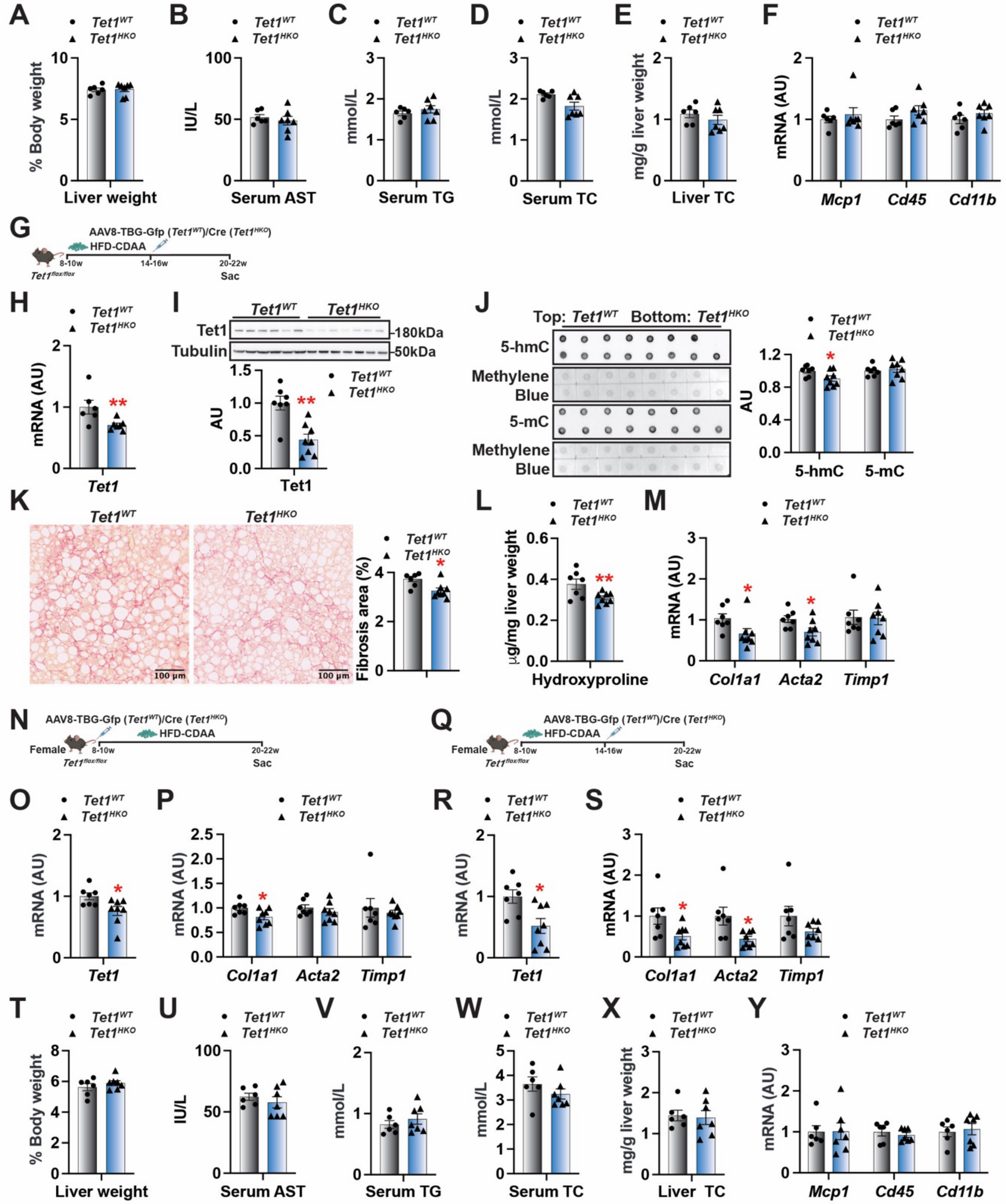


**Fig. S2. Characterization of hepatocyte-specific Tet1 deletion in HFD-CDAA and WD+$CCl_4$ MASH mice. Related to Figure 2.** (A-F) Metabolic and inflammatory parameters in male $Tet1^{flox/flox}$ mice injected with AAV8-TBG-Gfp or AAV8-TBG-Cre and fed HFD-CDAA for 12 weeks (n=6 and 7): Liver weight to body weight ratio (%) (A); Serum AST level (B); Serum TG and TC levels (C, D); Liver TC levels (E); mRNA levels of liver inflammatory genes (F); (G) Schematic for hepatocyte-specific Tet1 deletion initiated midway through HFD-CDAA feeding. 8-10 weeks old $Tet1^{flox/flox}$ mice were fed with HFD-CDAA for 12 weeks and injected with AAV8-TBG-Gfp or AAV8-TBG-Cre after 6 weeks of HFD-CDAA feeding (n=7 and 8); (H) Liver *Tet1* mRNA level; (I) Liver Tet1 protein level; (J) Liver 5-hmC and 5-mC levels; (K) Representative image of liver Sirius red staining (left) and quantitation of fibrotic area (right) (scale bar, 100μm); (L) Liver hydroxyproline content; (M) mRNA levels of liver fibrogenic genes; (N) Schematic for female hepatocyte-specific Tet1 deletion in the HFD-CDAA MASH model. 8-10 weeks old $Tet1^{flox/flox}$ female mice were injected with AAV8-TBG-Gfp or AAV8-TBG-Cre and fed HFD-CDAA for 12 weeks (n=7 and 8); (O) Liver *Tet1* mRNA level; (P) mRNA levels of liver fibrogenic genes; (Q) Schematic for *Tet1* deletion in female mice after 6 weeks of HFD-CDAA feeding (n=7 and 8); (R) Liver *Tet1* mRNA level; (S) mRNA levels of liver fibrogenic genes; (T-Y) Metabolic and inflammatory parameters in male $Tet1^{HKO}$ mice subjected to WD+$CCl_4$ regimen (n=6 and 7): Liver weight to body weight ratio (%) (T); Serum AST level (U); Serum TG and TC levels (V, W); Liver TC levels (X); mRNA levels of liver inflammatory genes (Y). All data are presented as mean ± sem. $*p < 0.05$, and $**p < 0.01$ as compared to indicated control by two-tailed unpaired Student’s t test.

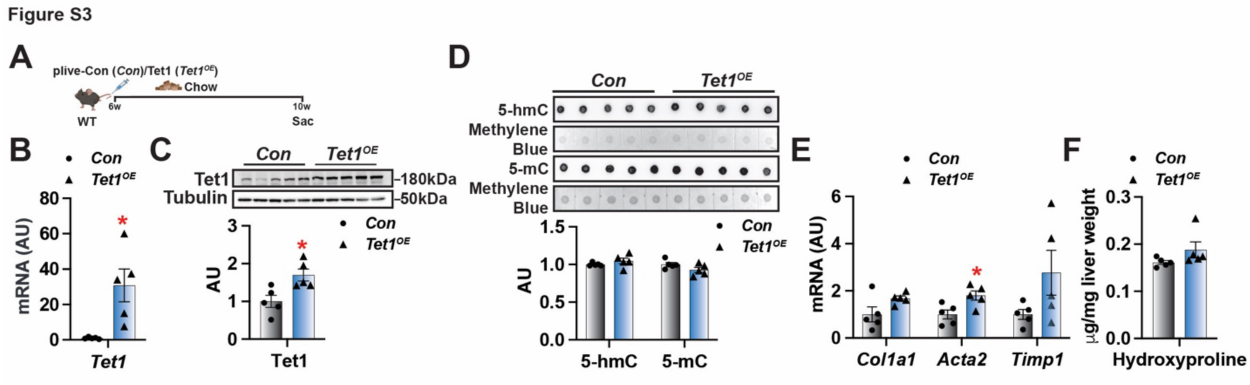


**Fig. S3. Hepatocyte Tet1 overexpression has minimal effects on fibrogenesis under basal conditions. Related to Figure 3.** (A) Schematic for overexpressing hepatocyte Tet1 in chow diet-fed mice. 6 weeks old WT mice were hydrodynamically injected with plive-Con or plive-Tet1 plasmid and fed chow diet for 4 weeks (n=5 per group); (B) Liver *Tet1* mRNA level; (C) Liver Tet1 protein level; (D) Liver 5-hmC and 5-mC levels; (E) mRNA levels of liver fibrogenic genes; (F) Liver hydroxyproline content. All data are presented as mean ± sem. *$p < 0.05$ as compared to indicated control by two-tailed unpaired Student’s t test.

Figure S4

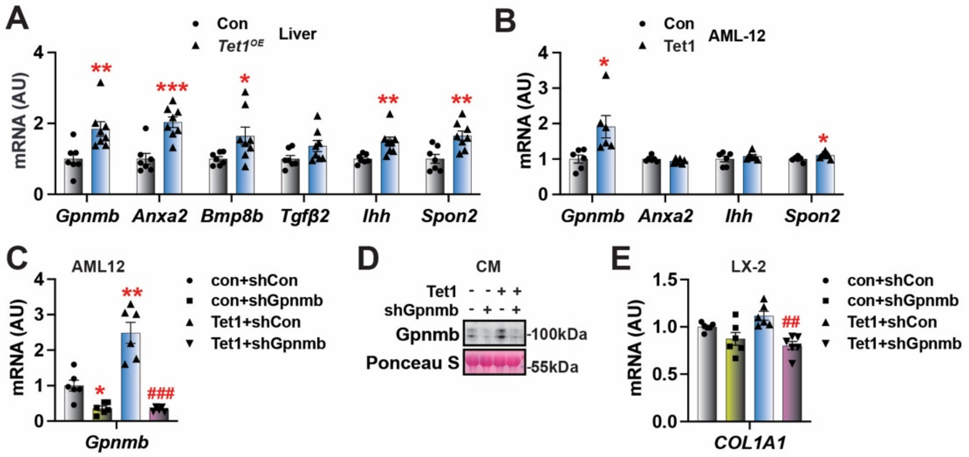


**Fig. S4. Validation of potential Tet1 downstream targets identified by RNA-seq. Related to Figure 4.** (A, B) mRNA levels of hepatocyte-derived secretory genes in the liver of hepatocyte Tet1-overexpressing MASH mice (A) (n=7 and 8) and AML-12 hepatocytes (B) (n=6 per group); (C) *Gpnmb* mRNA level in AML12 hepatocytes transfected with or without Tet1 overexpression plasmid in the presence or absence of sh-Gpnmb (n=6 per group); (D) Gpnmb protein level in the conditioned medium (CM) collected from (C); (E) *COL1A1* mRNA level in LX-2 cells treated with CM from (D) (n=6 per group); All data are presented as mean ± sem. $*p < 0.05$, $**p < 0.01$, and $***p < 0.001$ as compared to indicated control, $^{\#}p < 0.05$, $^{\#\#}p < 0.01$ and $^{\#\#\#}p < 0.001$ as compared to Tet1-overexpression condition in (C-E) by two-tailed unpaired Student’s t test (two groups) or two-way ANOVA followed by Tukey's post-hoc test for multiple comparisons.

Figure S5

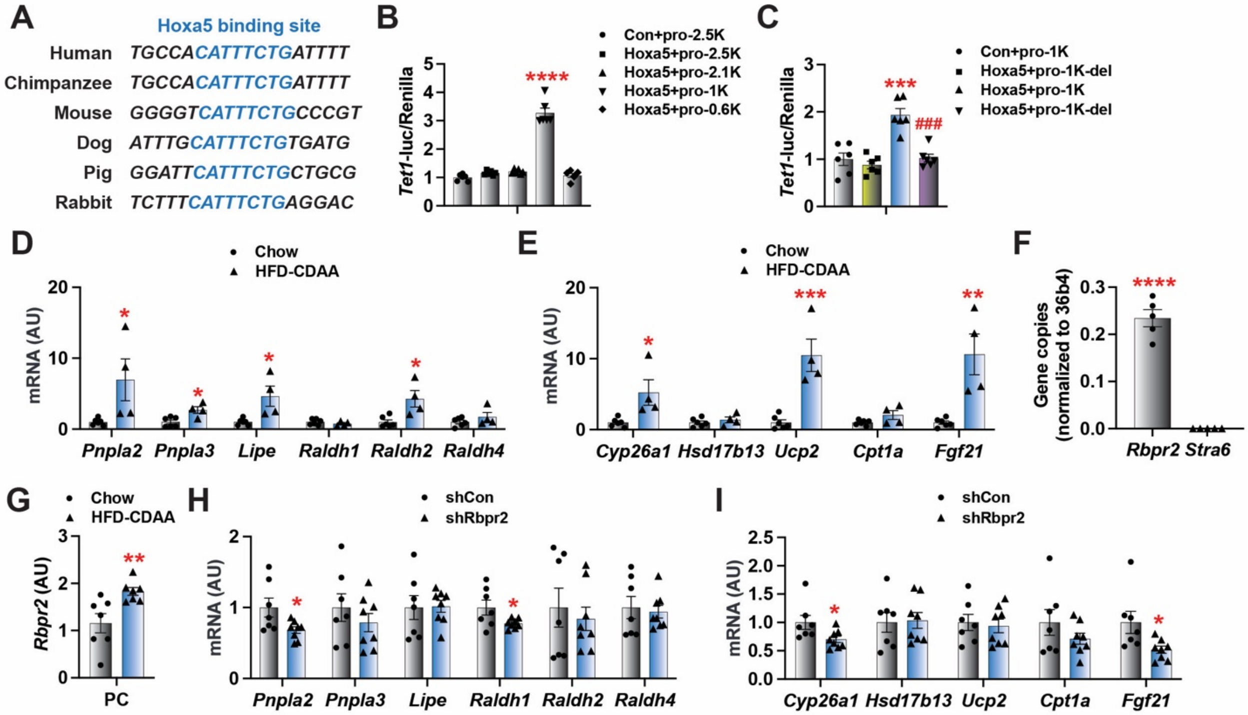



**Fig. S5. Validation of Hoxa5 binding site on Tet1 promoter and expression of retinoid catabolism genes in HFD-CDAA hepatocytes or Rbpr2-knockdown liver. Related to Figure 5.** (A) Conserved Hoxa5 binding sites across species; (B, C) Luciferase reporter assay of *Tet1* promoter construct harboring wild-type (B) or deleted (C) Hoxa5 binding sites in Hoxa5-overexpressing AML-12 hepatocytes (n=6 per group); (D, E) mRNA levels of retinyl ester hydrolases and retinaldehyde dehydrogenases (D), RA-degrading enzyme and canonical RA downstream targets (E) in hepatocytes isolated from mice fed with chow diet or HFD-CDAA for 12 weeks (n=7 and 4); (F) Absolute qPCR quantification of liver *Rbpr2* and *Stra6* mRNA copies in chow diet fed WT mice (n=5 per group); (G) Hepatocyte *Rbpr2* mRNA level in WT mice fed chow diet or HFD-CDAA for 12 weeks (n=7 per group); (H, I) mRNA levels of retinyl ester hydrolases and retinaldehyde dehydrogenases (H), RA-degrading enzyme and canonical RA downstream targets (I) in Rbpr2-knockdown MASH liver (n=7 and 8). All data are presented as mean ± sem. $*p < 0.05$, $**p < 0.01$, $***p < 0.001$, and $****p < 0.0001$ as compared to indicated control by two-tailed unpaired Student’s t test (two groups).

Figure S6

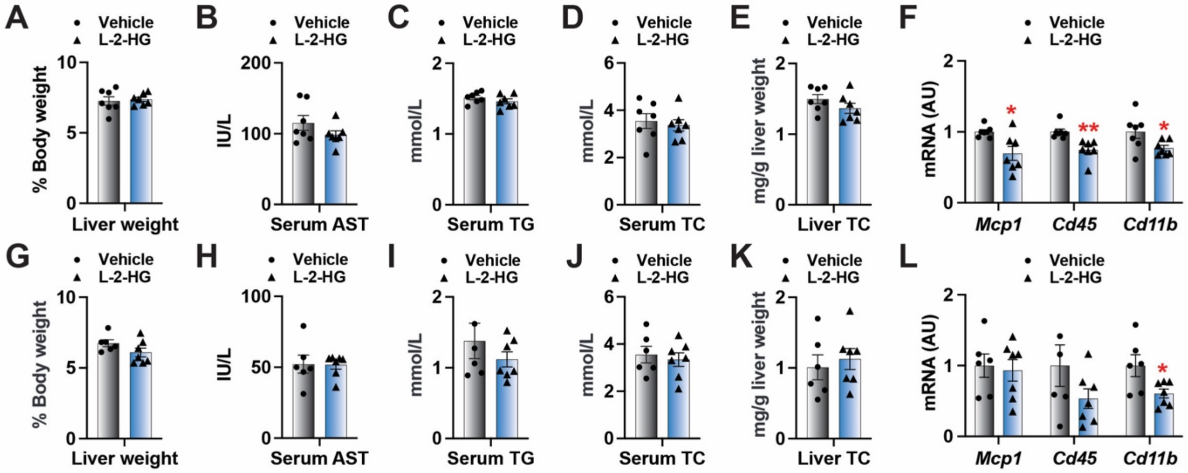



**Fig. S6. Characterization of L-2-HG treated MASH mice. Related to Figure 6.** (A-F) Liver weight to body weight ratio (%) (A), Serum AST level (B), Serum TG level (C), Serum TC level (D), liver TC level (E) and mRNA levels of liver inflammatory genes (F) in vehicle or L-2-HG treated HFD-CDAA MASH mice (n=7 per group); (G-L) Liver weight to body weight ratio (%) (G), Serum AST level (H), Serum TG level (I), Serum TC level (J), liver TC level (K) and mRNA levels of liver inflammatory genes (L) in vehicle or L-2-HG treated WD+$CCl_4$ MASH mice (n=6 and 7). All data are presented as mean ± sem. $*p < 0.05$, and $**p < 0.01$ as compared to indicated control by two-tailed unpaired Student’s t test.

**Table S1. Sequences of qPCR primers**

| Gene | Sequence |
| --- | --- |
| *Tet1* forward (mouse) | 5′-ACACAGTGGTGCTAATGCAG-3′ |
| *Tet1* reverse (mouse) | 5′-AGCATGAACGGGAGAATCGG-3′ |
| *Hoxa5* forward (mouse) | 5′- CTCATTTTGCGGTCGCTATCC -3′ |
| *Hoxa5* reverse (mouse) | 5′- ATCCATGCCATTGTAGCCGTA -3′ |
| *Gpnmb* forward (mouse) | 5′-GCTGGTCTTCGGATGAAAATGA -3′ |
| *Gpnmb* reverse (mouse) | 5′- CCACAAAGGTGATATTGGAACCC -3′ |
| *Rbpr2* forward (mouse) | 5′- CAAGGACAGGAAGCTGCAGA -3′ |
| *Rbpr2* reverse (mouse) | 5′- TCTGAGCATGACAAGCCTGG -3′ |
| *Stra6* forward (mouse) | 5′-AGGCATCTGAGAATGGAAGCCAGA -3′ |
| *Stra6* reverse (mouse) | 5′- AGCAGAACCAGGAACGACAGTGAA -3′ |
| *Col1a1* forward (mouse) | 5′- GCTCCTCTTAGGGGCCACT -3′ |
| *Col1a1* reverse (mouse) | 5′- CCACGTCTCACCATTGGGG -3′ |
| *Acta2* forward (mouse) | 5′- ATGCTCCCAGGGCTGTTTTCCCAT -3′ |
| *Acta2* reverse (mouse) | 5′- GTGGTGCCAGATCTTTTCCATGTCG -3′ |
| *Timp1* forward (mouse) | 5′- CTCAAAGACCTATAGTGCTGGC -3′ |
| *Timp1* reverse (mouse) | 5′- CAAAGTGACGGCTCTGGTAG -3′ |
| *Mcp1* forward (mouse) | 5′- TTAAAAACCTGGATCGGAACCAA -3′ |
| *Mcp1* reverse (mouse) | 5′- GCATTAGCTTCAGATTTACGGGT -3′ |
| *Cd45* forward (mouse) | 5′- GTTTTCGCTACATGACTGCACA -3′ |
| *Cd45* reverse (mouse) | 5′- AGGTTGTCCAACTGACATCTTTC -3′ |
| *Cd11b* forward (mouse) | 5′- GGGAGGACAAAAACTGCCTCA -3′ |
| *Cd11b* reverse (mouse) | 5′- ACAACTAGGATCTTCGCAGCAT -3′ |
| *Lrat* forward (mouse) | 5′- CCGTCCCTATGAAATCAGCTC -3′ |
| *Lrat* reverse (mouse) | 5′- ATGGGCGACACGGTTTTCC -3′ |
| *Rbp4* forward (mouse) | 5′- AGTCAAGGAGAACTTCGACAAGG -3′ |
| *Rbp4* reverse (mouse) | 5′- CAGAAAACTCAGCGATGATGTTG -3′ |
| *Dgat1* forward (mouse) | 5′- TCCGTCCAGGGTGGTAGTG -3′ |
| *Dgat1* reverse (mouse) | 5′- TGAACAAAGAATCTTGCAGACGA -3′ |
| *Dgat2* forward (mouse) | 5′- GCGCTACTTCCGAGACTACTT -3′ |
| *Dgat2* reverse (mouse) | 5′- GGGCCTTATGCCAGGAAACT -3′ |
| *Pnpla2* forward (mouse) | 5′- GGATGGCGGCATTTCAGACA -3′ |
| *Pnpla2* reverse (mouse) | 5′- CAAAGGGTTGGGTTGGTTCAG -3′ |
| *Pnpla3* forward (mouse) | 5′- TCACCTTCGTGTGCAGTCTC -3′ |
| *Pnpla3* reverse (mouse) | 5′- CCTGGAGCCCGTCTCTGAT -3′ |
| *Lipe* forward (mouse) | 5′- CCAGCCTGAGGGCTTACTG -3′ |
| *Lipe* reverse (mouse) | 5′- CTCCATTGACTGTGACATCTCG -3′ |
| *Raldh1* forward (mouse) | 5′- ATACTTGTCGGATTTAGGAGGCT -3′ |
| *Raldh1* reverse (mouse) | 5′- GGGCCTATCTTCCAAATGAACA-3′ |
| *Raldh2* forward (mouse) | 5′- CAGAGAGTGGGAGAGTGTTCC -3′ |
| *Raldh2* reverse (mouse) | 5′- CACACAGAACCAAGAGAGAAGG -3′ |
| *Raldh4* forward (mouse) | 5′- GGAGTTAGCTCAGGCAGAATCT -3′ |
| *Raldh4* reverse (mouse) | 5′- AGCGAAGAACCGGAAGTTCAG -3′ |
| *Cyp26a1* forward (mouse) | 5′- AAGCTCTGGGACCTGTACTGT -3′ |

| | |
| --- | --- |
| *Cyp26a1* reverse (mouse) | 5′- CTCCGCTGAAGCACCATCT -3′ |
| *Hsd17b13* forward (mouse) | 5′- GATCCTGGAAAAAGGACCTGG -3′ |
| *Hsd17b13* reverse (mouse) | 5′- GTCTGAAGAGGGTGTCAAATCC -3′ |
| *Ucp2* forward (mouse) | 5′- ATGGTTGGTTTCAAGGCCACA -3′ |
| *Ucp2* reverse (mouse) | 5′- CGGTATCCAGAGGGAAAGTGAT -3′ |
| *Cpt1a* forward (mouse) | 5′- GCGAAGTGTCGGCAGACCTA -3′ |
| *Cpt1a* reverse (mouse) | 5′- TGTTCCGATTCGTCCAACGT -3′ |
| *Fgf21* forward (mouse) | 5′- CTGCTGGGGGTCTACCAAG -3′ |
| *Fgf21* reverse (mouse) | 5′- CTGCGCCTACCACTGTTCC -3′ |
| *Tet2* forward (mouse) | 5′- AGAGAAGACAATCGAGAAGTCGG -3′ |
| *Tet2* reverse (mouse) | 5′- CCTTCCGTACTCCCAAACTCAT -3′ |
| *Tet3* forward (mouse) | 5′- TCTCTGAAGGGTGGATTGTCC -3′ |
| *Tet3* reverse (mouse) | 5′- TCTCTGAAGGGTGGATTGTCC -3′ |
| *Albmin* forward (mouse) | 5′- TGCTTTTTCCAGGGGTGTGTT -3′ |
| *Albmin* reverse (mouse) | 5′- TTACTTCCTGCACTAATTTGGCA -3′ |
| *Desmin* forward (mouse) | 5′- GTGGATGCAGCCACTCTAGC -3′ |
| *Desmin* reverse (mouse) | 5′- TTAGCCGCGATGGTCTCATAC -3′ |
| *Emr1* forward (mouse) | 5′- TGACTCACCTTGTGGTCCTAA -3′ |
| *Emr1* reverse (mouse) | 5′- CTTCCCAGAATCCAGTCTTTCC -3′ |
| *Vwf* forward (mouse) | 5′- CTTCTGTACGCCTCAGCTATG -3′ |
| *Vwf* reverse (mouse) | 5′- GCCGTTGTAATTCCCACACAAG -3′ |
| *Spon2* forward (mouse) | 5′- ATGGAAAACGTGAGTCTTGCC -3′ |
| *Spon2* reverse (mouse) | 5′- TGATGCTGTATCTAGCCAGAGG -3′ |
| *Anax2* forward (mouse) | 5′- ATGTCTACTGTCCACGAAATCCT -3′ |
| *Anax2* reverse (mouse) | 5′- CGAAGTTGGTGTAGGGTTTGACT -3′ |
| *Bmp8b* forward (mouse) | 5′- CCGGGACTCCTATGGCTACT -3′ |
| *Bmp8b* reverse (mouse) | 5′- CATCCGTCATGGCACGGTA -3′ |
| *Tgfβ2* forward (mouse) | 5′- TCGACATGGATCAGTTTATGCG -3′ |
| *Tgfβ2* reverse (mouse) | 5′- CCCTGGTACTGTTGTAGATGGA -3′ |
| *Ihh* forward (mouse) | 5′- CTCTTGCCTACAAGCAGTTCA -3′ |
| *Ihh* reverse (mouse) | 5′- CCGTGTTCTCCTCGTCCTT -3′ |
| *36b4* forward (mouse) | 5′- AGATTCGGGATATGCTGTTGGC -3′ |
| *36b4* reverse (mouse) | 5′- TCGGGTCCTAGACCAGTGTTC -3′ |
| *18s* forward (mouse) | 5′- AAACGGCTACCACATCCAAG -3′ |
| *18s* reverse (mouse) | 5′- CCTCCAATGGATCCTCGTTA -3′ |
| *Arf3* forward (mouse) | 5′- ACCTTCTGAAGAGCCTAATCGG -3′ |
| *Arf3* reverse (mouse) | 5′- CCACCTACGTCCCAGACTG -3′ |
| *COL1A1* forward (human) | 5′- GTGCGATGACGTGATCTGTGA -3′ |
| *COL1A1* reverse (human) | 5′- CGGTGGTTTCTTGGTCGGT -3′ |
| *36B4* forward (human) | 5′- CAGATTGGCTACCCAACTGTT -3′ |
| *36B4* reverse (human) | 5′- GGAAGGTGTAATCCGTCTCCAC -3′ |
